# Sampling effort in shallow rocky reef monitoring: from current practice to sampling recommendations for fish, macroalgae and macroinvertebrates

**DOI:** 10.64898/2026.12.17.774828

**Authors:** Maria Vigo, Maria Sini, Laura Tamburello, Akrem Dridi, Antoni Vivó-Pons, Antonio Di Franco, Sylvaine Giakoumi

**Affiliations:** Department of Integrative Ecology, Stazione Zoologica Anton Dohrn, Sicily Marine Centre, Lungomare Cristoforo Colombo (Complesso Roosevelt), Palermo, Italy; Department of Marine Sciences, University of the Aegean, Lesvos, Greece; Centre d’Estudis Avançats de Blanes, CEAB-CSIC, C/Accés a la Cala Sant francesc 14, 17300 Blanes, Girona, Spain

**Author notes:** Corresponding authors: Maria Vigo; Sylvaine Giakoumi.

**Keywords:** biodiversity surveys, underwater visual census (UVC), diversity metrics, replication, infralittoral rocky reefs, sampling precision, community composition

## Abstract

Mediterranean shallow rocky reefs are exposed to multiple anthropogenic stressors that alter biodiversity and community composition. Long-term monitoring is needed to track these changes and evaluate responses to conservation measures. However, monitoring efforts across the Mediterranean remain fragmented, with limited standardisation and no clear definition of minimum sampling effort. This study aimed to identify the commonly used monitoring methods and estimate the within-site replication needed to characterise fish, macroalgal and macroinvertebrate assemblages. A literature review revealed variability in methods, sampling unit sizes and replication. We evaluated within-site replication for three monitoring methods across five Mediterranean regions: 25 × 5 m belt transects for fish, 25 × 25 cm photoquadrats for macroalgae and encrusting invertebrates, and 50 × 50 cm visual quadrats for other invertebrates. First, we assessed taxon accumulation and incidence-based sample coverage against 85% and 90% thresholds. Then, we quantified the precision of community composition estimates using multivariate pseudo-standard error (MultSE) based on marginal gains of 5–2.5% with increasing sampling effort, together with an absolute value below 0.15. Based on these criteria, regional estimates suggested a minimum of 7–8 belt transects per site, 10 photoquadrats per depth zone (3–7 and 8–15 m), and 30 visual quadrats pooling both depth zones as a site-level sampling target. These recommendations provide a basis for standardising monitoring protocols for shallow rocky reefs and improving comparability across the Mediterranean Sea. However, sampling effort could be adapted in relation to ecological components of interest, spatial heterogeneity and specific monitoring objectives.

## 1. INTRODUCTION

Temperate rocky reefs are among the most biologically diverse and productive marine ecosystems, supporting a wide range of species and providing essential ecological functions and ecosystem services (Bennett et al., 2015; Blamey and Bolton, 2018; Russell, 2020). These habitats sustain complex food webs, provide shelter and nursery grounds for numerous marine organisms, and contribute to coastal productivity, fisheries, and human well-being (Steneck et al., 2002; Coleman and Wernberg, 2017). Despite their ecological and socio-economic importance, temperate rocky reefs face increasing threats from cumulative effects of multiple anthropogenic stressors operating at global and local scales (Shears and Ross, 2010; Bevilacqua et al., 2021; Stuart-Smith et al., 2022). The combined effects of these stressors can alter ecological processes, trigger trophic cascades, disrupt community structure, drive shifts in species composition, and ultimately lead to habitat degradation and biodiversity loss (Vergés et al., 2014a; Chust et al., 2024; Zarzyczny et al., 2024). In response to these threats, conservation efforts, including the designation of marine protected areas, have increased in an attempt to reverse these negative trajectories (Edgar et al., 2014).

To assess ecosystem responses to disturbances and evaluate the effectiveness of conservation and management efforts, long-term monitoring is essential (Lindenmayer and Likens, 2010; Reynolds et al., 2011). A variety of monitoring techniques have been developed and widely applied to assess the ecological condition and temporal dynamics of temperate rocky reef ecosystems (Murray et al., 2006; Van Rein et al., 2009). Traditional approaches predominantly rely on diver-based surveys, including underwater visual census (UVC) along line or belt transects, and visual quadrat sampling, which allow the quantification of fish assemblages, mobile invertebrates and sessile benthic communities (Sala et al., 2012; Edgar et al., 2020; Giakoumi et al., in press). For benthic community and habitat assessment, photoquadrats and video transects are frequently employed to estimate species composition, abundance and cover, providing permanent visual records that facilitate comparisons across sites and monitoring periods (Trygonis and Sini, 2012; Derviche et al., 2025; Giakoumi et al., in press).

Beyond the choice of the sampling technique, the effectiveness of a monitoring program depends on its ability to estimate spatial and temporal trends that are both accurate (low bias) and precise (low uncertainty) (Reynolds et al., 2011; Jones et al., 2015). Achieving this is challenging because ecological data are strongly shaped by spatial and temporal variability, the magnitude of which is rarely known beforehand, and because limited resources (e.g., time, cost, availability of trained observers) often force trade-offs between spatial coverage, replication, and sampling frequency (Field et al., 2005; McDonald-Madden et al., 2010; Molloy et al., 2010). In this context, defining an appropriate sample size is a key decision in the design of monitoring programs, as it directly influences the reliability and statistical robustness of the results (Anderson and Santana-Garcon, 2015; Guerra-Castro et al., 2021; Bravo et al., 2025). In rocky reef monitoring, determining the number of sampling units (e.g., transects or quadrats) is particularly important to ensure that the observed patterns accurately reflect the spatial and temporal variability of benthic communities (Paraviccini et al., 2009; Gallon et al., 2013). Insufficient replication may underestimate taxon richness and yield imprecise estimates of abundance and community composition, limiting the characterisation of within-site heterogeneity and the detection of ecological differences (Jones et al., 2015). Conversely, an excessively large sample size usually requires considerable time, financial resources, and logistical effort without providing a proportional improvement in data quality (Bravo et al., 2025). Therefore, sample size should be carefully determined by balancing statistical requirements, the expected variability of the ecological parameters under investigation, the spatial scale of the study, and the available resources (Guerra-Castro et al., 2021; Bravo et al., 2025). This is particularly relevant for long-term monitoring programs, where a consistent and statistically adequate sampling design is essential to detect changes in rocky reef communities and distinguish ecological trends due to disturbance or intervention from natural fluctuations (Lindenmayer and Likens, 2010).

In the Mediterranean Sea, shallow infralittoral rocky reefs have been heavily impacted and altered by multiple local and global stressors and their combined effects (Micheli et al., 2013; Bevilacqua et al., 2021; Verdura et al., 2023). The Mediterranean Sea, similarly to other temperate marine regions, is undergoing the so-called “tropicalisation” process, which is characterised by the combination of (i) rising water temperatures and climatic anomalies; (ii) the arrival and establishment of (sub)tropical species; and (iii) the decline or retreat of native (sub)boreal species (Azzola et al., 2026). This process has led to native species population declines, macroalgal forest loss, community changes, and mass mortality events (Vergés et al., 2014b; Yeruham et al., 2015; Givan et al., 2018; Albano et al., 2021; Garrabou et al., 2022). To better observe and understand these changes at large spatial and long temporal scales, standardised monitoring efforts that collect a common minimum dataset across the basin are necessary. Currently, monitoring efforts of shallow rocky reefs across the Mediterranean Sea remain fragmented and lack harmonisation (Giakoumi et al., in press).

In this study, we aimed to contribute to the standardisation of shallow rocky reef monitoring in the Mediterranean Sea by (i) identifying the sampling methods and tools most commonly used to monitor shallow infralittoral rocky ecosystems in the Mediterranean Sea, and (ii) evaluating the within-site replication needed to describe fish, macroalgal and sessile macroinvertebrate assemblages across the basin. To this end, we applied three sampling methodologies (i.e. 25 × 5 m belt transects for fish, 25 × 25 cm photoquadrats for macroalgae and encrusting invertebrates, and 50 × 50 cm visual quadrats for other invertebrates) in five regions of the Mediterranean Sea that may differ in their physical and biotic characteristics owing to their geographic position. We evaluated sampling effort from three complementary perspectives: (i) the contribution of successive sampling units to observed taxon accumulation, assessed using the novelty ratio (the proportion of new taxa added by each additional sampling unit); (ii) the number of replicates (i.e., sampling units) required to reach 85% and 90% sample coverage, estimated by interpolation and extrapolation; and (iii) the precision of the community estimate for each sampling method, defined as the consistency of the estimate across repeated samples of the same sampling size. Precision was assessed from two perspectives: efficiency, the marginal gain in precision as sampling units are added, and sufficiency, the sampling uncertainty remaining at each number of units.

## 2. MATERIAL AND METHODS

### 2.1. Reviewing sampling methods

To identify the methods, sampling tools, sampling units, and replication levels commonly used to assess shallow infralittoral rocky reefs in the Mediterranean Sea, we conducted a targeted analysis of the literature identified through a recent regional scoping review of monitoring approaches for Mediterranean rocky reefs (Giakoumi et al., in press). Specifically, from the 164 publications compiled by Giakoumi et al. (in press), we selected those focusing on the shallow infralittoral zone (0.5–30 m depth) and extracted information on the methods used to assess the composition and structure of fish, macroalgal, and sessile invertebrate assemblages. For each publication, we recorded: (i) the assessment approach (e.g., in situ visual surveys, video sampling, etc.); (ii) the sampling tool (e.g., belt transects, stationary point sampling, etc.); (iii) the size of the smallest sampling unit employed (e.g., 25 × 5 m, 50 × 4 m belt transects, etc.); (iv) the number of sampling units per site (e.g., 6 transects, 15 quadrats, etc.); and (v) the metrics used to characterise assemblages or communities (e.g., density, biomass, species richness, etc.).

Studies conducted in caves were excluded, as the specific environmental conditions and associated sampling approaches of these habitats could introduce additional methodological variability, potentially confounding comparisons among monitoring protocols used in open rocky reef habitats.

### 2.2. Field surveys and sampling design

Based on the preliminary findings of the literature review, we selected the most commonly employed survey methods: belt transects for fish assemblages and photoquadrats for macroalgal and encrusting invertebrates. Additionally, we selected visual quadrats for the combined assessment of sea urchins and other macroinvertebrates (>5 cm in size), hereafter referred to as “other invertebrates”. Although this wasn’t the most common assessment tool for other invertebrates, we selected it for compatibility with methods that allow the estimation of composite ecological indices (e.g., reef-EBQI; Thibaut et al. 2017). These methods were applied across five regions of the Mediterranean Sea (Fig.1A from west to east; see Supplementary Material Table S1): the Balearic Sea (Catalan coast), the Ligurian Sea (Tuscan coast and islands), the northern Adriatic Sea (Istrian coast and islands), the Aegean Sea (Cyclades Islands), and the Levantine Sea (Israeli coast).

**Figure 1.**
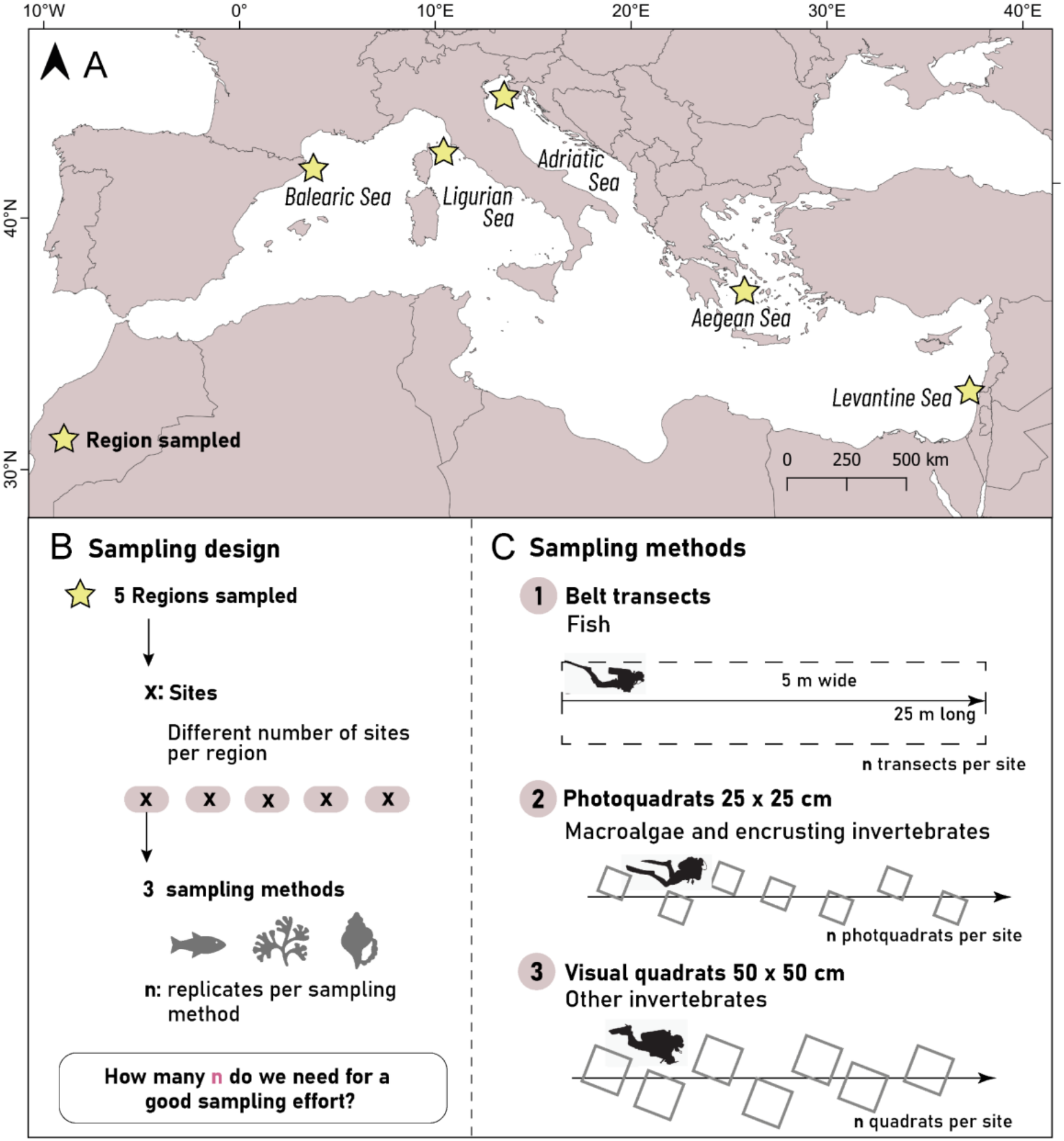
Study design indicating (A) the map showing the five study regions, (B) the schematic sampling design conducted in each region, and (C) the illustrations of the sampling methods used for each biotic group: belt transects for fish, photoquadrats for macroalgae and encrusting invertebrates, and visual quadrats for other invertebrates (> 5 cm).

In each of the five zones, we sampled between 10 and 16 sites (Fig. 1B; Table 1), each defined as an area of approximately 300 m x 50 m of rocky habitat. Sampling effort was distributed in two depth zones: (i) the shallow depth zone between 3 and 7 m and (ii) the deeper zone between 8 and 15 m (or down to a maximum of 20 m, depending on the depth range of the rocky habitat). Specifically, the lower limits of the depth zones varied according to the specificities of the study region (e.g., in the northern Adriatic, the maximum depth of rocky reefs was at about 8 m depth) or of the specific site (e.g., often in the central Aegean Sea, the rocky reefs are shallow, succeeded by sandy bottoms or seagrass meadows).

**Table 1.** Sampling effort per geographic region (alphabetical order) and sampling method. For each region and method, the table provides the number of sites sampled (n) and the range of sampling units per site (x; minimum and maximum number) for fish [F] (belt transects, 25 x 5 m), macroalgae [M] and encrusting invertebrates [EI] (photoquadrats, 25 × 25 cm) and other invertebrates [OI] (visual quadrats, 50 × 50 cm), in shallow and deep depth zones. A sampling unit is one belt transect, photoquadrat, or visual quadrat; – indicates that the method was not applied.

|  | **Belt transect [F]** |  | **Photoquadrats shallow [M&EI]** |  | **Photoquadrats deep [M&EI]** |  | **Visual quadrats shallow [OI]** |  | **Visual quadrats deep [OI]** |  |
| **REGION** | **n** | **x (min-max)** | **n** | **x (min-max)** | **n** | **x (min-max)** | **n** | **x (min-max)** | **n** | **x (min-max)** |
|---|---|---|---|---|---|---|---|---|---|---|
| **Adriatic Sea** | 10 | 6 - 9 | 10 | 15 | 6 | 14 - 15 | 10 | 15 | 6 | 15 |
| **Aegean Sea** | 10 | 6 - 8 | 10 | 15 | 8 | 14 - 15 | 10 | 11-15 | 8 | 15 |
| **Balearic Sea** | 13 | 3 | – | – | 13 | 15 | – | – | 13 | 15 - 30 |
| **Levantine Sea** | 16 | 3 - 4 | – | – | 4 | 15 | – | – | 8 | 3 - 22 |
| **Ligurian Sea** | 14 | 6 - 8 | 9 | 8 - 15 | 9 | 15 | 8 | 15 | 8 | 15 |

In each depth zone, we employed (i) 25 x 5 m belt transects for fish, (ii) 25 x 25 cm photoquadrats for macroalgae and encrusting invertebrates, and (iii) 50 x 50 cm visual quadrats for other invertebrates (Fig. 1C). Although belt transects were distributed across the two depth zones, as were the photoquadrats and visual quadrats, fish assemblage composition is generally consistent across shallow infralittoral reefs. Therefore, sampling replication was assessed across both depth zones. Occasionally, rocky substrates were restricted to shallow depths, and thus reduced sampling effort was employed. The number of sampling units per site and depth zone differed across regions (Table 1) due to variation in available resources and/or logistic constraints.

### 2.3. Taxon richness, accumulation and sample coverage

All analyses were based on presence-absence data within each sampling unit (belt transect, photoquadrat, or visual quadrat). Sampling units in which no taxa were recorded were retained in the analyses, as they represent valid sampling effort: they were counted as sampling units without incidences in the accumulation curves, richness estimators and sample coverage, and were assigned a ratio of novelty of 0. Analyses were conducted separately for each site, region, and sampling method.

Within each sampling method, organisms were identified to species level whenever possible, and when this was not feasible (e.g., because of small size, cryptic morphology or insufficient image resolution), they were assigned to genus or to morphological or morphofunctional groups (hereafter referred to as taxa). During belt transects and visual quadrats, organisms were identified in situ by different observers in each region. Macroalgae and encrusting invertebrates in the photoquadrats were identified from photos, which we annotated semi-automatically in CoralNet (Beijbom et al., 2015). A total of 64 random points per photo were annotated using a reusable label set common to all regions (https://cambiomed-biodiversa.com/guide/reference/labelset/), which provided consistent labelling for training this machine-learning classifier. The labels include the species that can be practically distinguished from one another in benthic photographs of the study areas and, otherwise, genus- or family-level labels, or morphofunctional groups.

For each site, expected taxon richness was calculated as a function of the cumulative number of sampling units added in random order, using the exact method described by Ugland et al. (2003) and implemented in the “specaccum” function of the R package *vegan* (Oksanen et al., 2026). Total taxon richness was estimated for each site using four incidence-based estimators: the bias-corrected Chao2 (Chao, 1987), the first- and second-order jackknife and the bootstrap (Smith and van Belle, 1984), using the “specpool” function of the R package *vegan*. Estimates were obtained separately for each site and then averaged across sites for each region and sampling method. Sample coverage at the observed sampling effort was estimated using the R package *iNEXT* (Hsieh et al., 2016) and expressed as a percentage. Results are reported as mean ± SD across sites, except where only one site was available. All these analyses were performed in the R software version 4.3.0 (2023-04-21) and RStudio version 2026.10.0 (R Core Team, 2026).

To describe the contribution of successive sampling units to the detection of new taxa, we calculated a ratio of novelty for each sampling unit *k* within a site, following the exact order in which the sampling units were surveyed in the field. This ratio was defined as the number of taxa not recorded in any of the preceding sampling units (1 to *k* − 1), divided by the total number of taxa recorded in sampling unit *k*. Values range from 0 (no new taxa) to 1 (all recorded taxa are new), with a value of 1 for the first sampling unit when at least one taxon was recorded. Sampling units with no recorded taxa were assigned a value of 0. The ratio was first averaged across sites within each region for each sampling-unit order, and then averaged across regions, giving equal weight to each region.

For each sampling method, we estimated how many sampling units were required to reach given levels of sampling coverage, defined as the proportion of the total incidence frequency (i.e., the sum, across taxa, of the number of sampling units in which each taxon was detected) that belongs to taxa already detected in the sample (Chao and Jost, 2012). Sample coverage represents the probability that a detection obtained during further sampling belongs to a taxon already recorded. Because it weights taxa according to their frequency of occurrence, it is less sensitive to the presence of less common taxa than observed species richness, allowing comparisons among sites with different sampling efforts at equivalent levels of coverage. For each site, sample coverage was estimated using the incidence-based estimator implemented in the R package *iNEXT* (Chao et al., 2014; Hsieh et al., 2025), which uses the numbers of taxa recorded in exactly one and exactly two sampling units to estimate the proportion of incidences that belong to undetected taxa. Coverage was interpolated for sampling-unit numbers below the observed effort and extrapolated beyond it. We then used the “estimateD” function to estimate the number of sampling units required to reach at least 80, 85, 90 and 95% sample coverage, rounding estimates up to the next integer. When the target coverage was below the coverage already attained, the estimate was obtained by interpolation; otherwise, extrapolation was used. Site estimates requiring more than twice the number of sampling units surveyed at that site were considered unreliable (Chao and Jost, 2012; Hsieh et al., 2016) and were excluded from the region-level mean estimates across sites. The four levels were used as a sensitivity analysis of how the required effort depends on the level of coverage targeted.

### 2.4. Precision of the sampling effort

We quantified variability and heterogeneity among sampling units using pairwise Jaccard dissimilarities (Jaccard, 1912), calculated from presence-absence data between sampling units within the same site using the R package *vegan* (Oksanen et al., 2026). Jaccard dissimilarity is undefined for two units with no taxa (0/0); such pairs were assigned a dissimilarity of 0, i.e. they were considered identical, whereas an empty unit compared with a unit with taxa has a dissimilarity of 1, so empty sampling units were retained. We calculated the root mean square of the pairwise Jaccard dissimilarities (equal to √(2V), where V is the pseudo-variance) between sampling units, ranging from 0 (identical sampling units) to 1 (no shared taxa), as a measure of within-site beta diversity (Anderson et al., 2006). We calculated values for each site and summarised them by region and method as the mean (± SD) across sites. Comparisons were made within sampling methods.

To assess the efficiency of the sampling effort for each sampling method, we used the simulation-based sampling protocol (SSP; Guerra-Castro et al., 2021). This approach simulates ecological data based on the observed data and uses the dissimilarity-based multivariate standard error (MultSE) as an estimator of precision to evaluate how adequate different sampling efforts are (Anderson and Santana-Garcon, 2015). This metric represents the precision with which the position of the centroid in a multivariate community space, based on an appropriate dissimilarity index, the Jaccard index, is guaranteed for a specific sampling effort. MultSE was estimated with the R package *SSP* (Guerra-Castro et al., 2021), using 30 communities simulated from the observed data of each site and sampling method, up to 15 sampling units per site, with 50 resampling repetitions per effort level. The fit between the simulated communities and our data was checked through their dispersion values, in which our data’s dispersion always fell within the simulated communities’ dispersion. Sampling effort was then assessed with two criteria. First, sampling effort efficiency was classified as suboptimal, optimal or redundant according to the gain in precision per additional sampling unit, expressed as percentage points of MultSE at two sampling units, using the default thresholds of 10, 5 and 2.5. As MultSE declines, these thresholds describe diminishing returns in precision rather than differences among assemblages. Second, sampling effort sufficiency was estimated using the absolute MultSE values, which measured how much the estimated community composition would vary from one sample to another if the sampling were repeated with a given number of units; a low value meant that different samples would give very similar results. In this study, we considered the effort sufficient when MultSE ≤ 0.15 (in Jaccard dissimilarity units), defining the sampling uncertainty. Note that this criterion quantifies sampling uncertainty only: it does not indicate whether all taxa were detected (addressed through accumulation curves and diversity estimators), nor the probability that a taxon detection belongs to a taxon already recorded (addressed through sampling coverage), nor does it account for identification error or the spatial and temporal representativeness of the sites.

## 3. RESULTS

### 3.1. Literature analysis

The literature analysis included 88 publications (see the list of documents in the Supplementary Material). Of these, 43 addressed methods for assessing fish, 44 for sessile invertebrates, and 56 for macroalgae. Some publications covered multiple biotic groups and used more than one assessment method per group. Consequently, the reported counts may exceed the total number of publications.

In situ visual surveys were the most commonly used method for assessing fish assemblages (n=40 studies), followed by video samples via towed camera or ROV (n=2), and fishing (n=2). More specifically, most studies used belt transects conducted with scuba or free diving (n=37), while a few of them used a different tool: stationary point sampling (n=2), time interval sampling (n=2), tracked roaming transects (n=2) or line-transects (n=1) for distance sampling, belt-transect sampling with ROV (n=1), time-lapse camera using motion sensing (n=1), trammel nets (n=1), spearfishing (n=1), and interviews/questionnaires (n=1). The sampling unit size most commonly used for belt transects was 25×5m (n=18); however, there was a great variety in the number of sampling units applied in the different studies (Fig. 2A). The metrics used to characterise assemblages or communities were abundance/density (n=24), biomass (n=23), diversity (n=18), occurrence (n=6), size (n=3), and sensitivity to physical, chemical and biological stressors of selected species (n=2).

**Figure 2.**
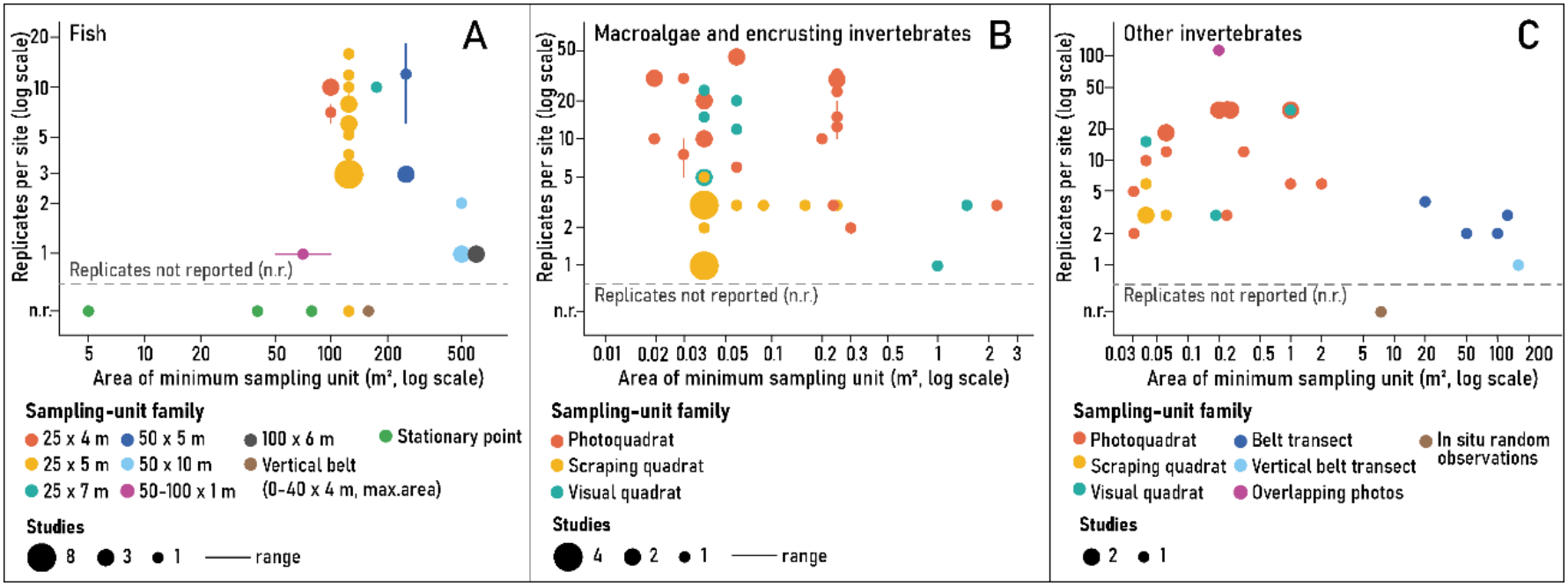
Sampling effort (number of sampling units per site vs. area of the minimum sampling unit, both on a log scale) reported in the reviewed bibliography for (A) fish, (B) macroalgae and encrusting invertebrates and (C) other invertebrates. Colours denote sampling-unit family, point size is proportional to the number of studies, lines show reported ranges, and n.r. indicates that the number of sampling units was not reported.

Macroalgal assemblages and encrusting invertebrates were mainly assessed through photo or video samples employed by divers (n=25), scraping or collection of organisms (n=17), or in situ visual surveys (n=14). A few studies used photo or video samples via towed cameras or ROVs (n=4), and one used eDNA metabarcoding. Photoquadrats were the most commonly used tool (n=24) displaying high variability in sizes and numbers of sampling units (Fig. 2B). Other studies used scraping quadrats (n=15), quadrats for in situ visual assessment (n=9), time-interval visual transects (n=3), ROV transects (n=3), belt-transects (n=2), collection of individual specimens by hand (n=2), unstructured observations (n=2), seascape images (n=1), and photogrammetry/orthomosaics (n=1). The metrics used to characterise assemblages or communities were cover (n=38), abundance (n=14), diversity (n=14), occurrence (n=9), biomass (n=4), structural complexity (n=2), sensitivity to stressors (n=1), and size (n=1).

Other invertebrates were mostly assessed through in situ visual surveys (n=23) or photo/video samples (n=18) through diving. Other methods included scraping/collection of organisms (n=9), photo or video samples via towed camera or ROV (n=5), or collection of information based on stakeholders’ perceptions (n=1). Divers used mainly photoquadrats (n=19) and belt transects (n=13) of various sizes and numbers of sampling units (Fig. 2C), as well as destructive methods such as scraping of quadrats, core sampling, and hand collection of specimens (n=7). Fewer studies used in situ visual estimates using quadrats (n=3), time-interval sampling (n=3), point-sampling along a transect (n=1), photogrammetry (n=1), seascapes photos (n=1), unstructured observations (n=1), and structured interviews/questionnaires (n=1). The metrics used to characterise assemblages or communities were mostly cover (n=17), abundance or density (n=14), diversity (n=13), and occurrence (n=10). Other metrics included were spatial distribution (n=4), sensitivity to stressors (n=4), biomass (n=3), body measurements (n=3), structural complexity (n=2), functional diversity (n=1), and population stability (n=1).

Notably, on rare occasions, site-level metrics assessment of different taxonomic groups was based on an expert’s opinion (e.g., Thibaut et al. 2017 - taxonomic group unspecified; Jacob et al. 2024 - for fish).

### 3.2. Taxon richness, accumulation and sample coverage

Mean observed richness in belt transects for fish ranged from 11 to 28 (Table 2; see more details in Supplementary Fig. S1). Richness estimators exceeded observed richness, with Chao2 or jackknife 2 giving the highest values and bootstrap the lowest (e.g., 18 observed taxa vs. Chao2=27.8, jackknife2=27.5, jackknife1=24.0 and bootstrap=20.5 in the Adriatic Sea with six transects). Mean sample coverage was above 90% with eight transects in the Adriatic, Aegean and Ligurian Seas (91.6–93.8%), and ranged from 85.2% to 92.8% with six transects in the same zones. Mean sample coverage was 84.0 ± 5.2% in Balearic sites sampled with three transects and 83.0 ± 13.4% in Levantine sites sampled with four transects (Table 2).

**Table 2.** Diversity metrics for the surveyed sampling, including the number of sampling units per site (x) and the number of sites (n). Observed richness (S, mean ± SD across sites), richness estimators (Chao2, jackknife 1 and 2, bootstrap) and sample coverage (mean ± SD) are reported per region (alphabetical order) and sampling method. Sampling methods were as follows: fish [F] (belt transects, 25 x 5 m), macroalgae [M] and encrusting invertebrates [EI] (photoquadrats, 25 × 25 cm) and other invertebrates [OI] (visual quadrats, 50 × 50 cm), in shallow, deep and pooled depth zones.

| **METHOD** | **REGION** | **x** | **n** | **S ± SD** | **Chao2** | **jack1** | **jack2** | **boot** | **Coverage (%)** |
|---|---|---|---|---|---|---|---|---|---|
| **Belt transects<br>[F]** | **Adriatic Sea** | **6** | **4** | 18 ± 4 | 27.75 | 24 | 27.53 | 20.54 | 85.23 ± 4.40 |
|  |  | **7** | **1** | 14 | 17.43 | 17.43 | 19.09 | 15.58 | 90.84 |
|  |  | **8** | **4** | 19 ± 2 | 32.57 | 24 | 27.7 | 20.98 | 91.64 ± 4.82 |
|  |  | **9** | **1** | 28 | 81.78 | 37.78 | 45.65 | 32.08 | 88.18 |
|  | **Aegean Sea** | **6** | **2** | 18 ± 3 | 23.05 | 23.42 | 25.62 | 20.55 | 89.59 ± 6.47 |
|  |  | **8** | **8** | 19 ± 4 | 27.02 | 23.73 | 25.81 | 21.37 | 93.78 ± 3.78 |
|  | **Balearic Sea** | **3** | **13** | 21 ± 4 | 26.88 | 27.36 | 29.54 | 24.05 | 84.04 ± 5.19 |
|  | **Levantine Sea** | **3** | **1** | 15 | 25.67 | 20.33 | 22.67 | 17.44 | 76.29 |
|  |  | **4** | **15** | 11 ± 2 | 16.45 | 14.4 | 15.69 | 12.63 | 82.99 ± 13.39 |
|  | **Ligurian Sea** | **6** | **4** | 19 ± 7 | 23.83 | 22.88 | 25.04 | 20.53 | 92.81 ± 2.48 |
|  |  | **7** | **1** | 28 | 30.2 | 33.14 | 33.26 | 30.81 | 95.45 |
|  |  | **8** | **9** | 22 ± 3 | 32 | 27.49 | 29.19 | 24.85 | 93.21 ± 4.19 |
| **Photoquadrats Shallow<br>[M&EI]** | **Adriatic Sea** | **15** | **10** | 22 ± 5 | 28.74 | 28.17 | 30.58 | 25 | 95.09 ± 2.32 |
|  | **Aegean Sea** | **15** | **9** | 16 ± 8 | 34.09 | 21.78 | 26.4 | 18.2 | 91.50 ± 2.93 |
|  |  | **16** | **1** | 7 | 9.81 | 9.81 | 12.44 | 8.11 | 90.63 |
|  | **Ligurian Sea** | **8** | **1** | 15 | 63.13 | 24.63 | 32.88 | 18.8 | 69.44 |
|  |  | **15** | **8** | 28 ± 5 | 40.94 | 36.02 | 39.9 | 31.4 | 93.23 ± 1.93 |
| **Photoquadrats Deep<br>[M&EI]** | **Adriatic Sea** | **15** | **5** | 20 ± 3 | 23.64 | 24.13 | 25.51 | 22.24 | 96.90 ± 1.34 |
|  |  | **14** | **1** | 10 | 10.93 | 11.86 | 11.99 | 10.97 | 97.81 |
|  | **Aegean Sea** | **14** | **1** | 8 | 11.71 | 11.71 | 13.56 | 9.65 | 86.73 |
|  |  | **15** | **9** | 17 ± 4 | 34.89 | 23.12 | 28.14 | 19.41 | 92.93 ± 2.75 |
|  | **Balearic Sea** | **15** | **13** | 24 ± 4 | 39.75 | 31.83 | 36.93 | 27.41 | 93.29 ± 1.32 |
|  | **Levantine Sea** | **15** | **4** | 19 ± 6 | 29.13 | 24.12 | 27.69 | 21.11 | 94.92 ± 3.12 |
|  | **Ligurian Sea** | **15** | **9** | 24 ± 5 | 36.53 | 30.96 | 34.63 | 27.19 | 93.94 ± 3.57 |
| **Visual quadrats<br>Shallow<br>[OI]** | **Adriatic Sea** | **15** | **10** | 7 ± 3 | 9.42 | 9.05 | 10.07 | 7.93 | 94.76 ± 4.14 |
|  | **Aegean Sea** | **11** | **1** | 5 | 9.09 | 7.73 | 9.45 | 6.16 | 78.37 |
|  |  | **15** | **9** | 7 ± 4 | 7.9 | 8.53 | 9.01 | 7.53 | 90.99 ± 6.32 |
|  | **Ligurian Sea** | **15** | **8** | 13 ± 4 | 24.09 | 18.01 | 21.37 | 15.1 | 85.79 ± 3.75 |
| **Visual quadrats<br>Deep<br>[OI]** | **Adriatic Sea** | **15** | **6** | 10 ± 3 | 15.17 | 13.27 | 14.96 | 11.49 | 92.46 ± 3.07 |
|  | **Aegean Sea** | **15** | **8** | 6 ± 2 | 11.18 | 9.28 | 11.4 | 7.53 | 82.29 ± 10.09 |
|  | **Balearic Sea** | **15** | **1** | 10 | 11.05 | 12.8 | 12.18 | 11.58 | 89.92 |
|  |  | **20** | **1** | 9 | 9.95 | 10.9 | 10.99 | 10.01 | 94.97 |
|  |  | **30** | **11** | 11 ± 4 | 15.53 | 14.61 | 16.04 | 12.74 | 92.85 ± 4.03 |
|  | **Levantine Sea** | **3** | **1** | 9 | 13.17 | 12.33 | 13.67 | 10.56 | 76.19 |
|  |  | **7** | **1** | 6 | 6.86 | 7.71 | 7.95 | 6.89 | 89.29 |
|  |  | **8** | **4** | 12 ± 2 | 17.39 | 16.09 | 18.58 | 13.55 | 82.84 ± 6.27 |
|  |  | **16** | **1** | 30 | 35.21 | 39.38 | 40.78 | 34.64 | 92.79 |
|  |  | **22** | **1** | 50 | 56.25 | 61.46 | 62.84 | 55.92 | 95.22 |
|  | **Ligurian Sea** | **15** | **8** | 7 ± 3 | 11.72 | 9.66 | 11.37 | 7.95 | 84.47 ± 11.47 |
| **Visual quadrats<br>All depths<br>[OI]** | **Adriatic Sea** | **15** | **4** | 10 ± 3 | 14.46 | 12.77 | 15.2 | 10.87 | 93.27 ± 4.25 |
|  |  | **30** | **6** | 11 ± 3 | 12.5 | 13.24 | 13.63 | 11.98 | 96.36 ± 2.04 |
|  | **Aegean Sea** | **15** | **2** | 12 ± 1 | 15.33 | 16.2 | 17.69 | 14 | 85.97 ± 2.82 |
|  |  | **30** | **8** | 9 ± 2 | 18.13 | 12.37 | 15.31 | 10.11 | 88.66 ± 7.29 |
|  | **Ligurian Sea** | **30** | **8** | 15 ± 4 | 25.64 | 20.56 | 23.9 | 17.45 | 90.00 ± 3.45 |

Mean observed richness using photoquadrats for macroalgae and encrusting invertebrates ranged from 16 to 28 taxa per site in shallow waters and from 17 to 24 in deep waters, in regions sampled at more than one site (Table 2; see more details in Supplementary Fig. S2-3). Estimators were again higher than observed richness, most markedly in the Aegean Sea (34.1 vs. 16 taxa in shallow and 34.9 vs. 17 in deep zones). With 15 photoquadrats per site, mean coverage was 91.5–95.1% in shallow waters (Adriatic, Aegean and Ligurian Seas) and 92.9–96.9% in deep waters (all five regions).

Observed richness in the visual quadrats conducted for other invertebrates was lower than in the other methods (6–15 taxa per site), and estimators were higher, with the largest ratio in the Ligurian Sea in shallow waters being Chao2=24.1 vs. 13 observed taxa (Table 2; see more details in Supplementary Fig. S4-5). With 15 visual quadrats, mean coverage ranged from 85.8% to 94.8% in shallow zones and from 82.3% to 92.5% in deep zones, and was lowest in the Aegean (82.3 ± 10.1%) and Ligurian Seas (84.5 ± 11.5%) in deep zones. In the Balearic Sea, 30 deep visual quadrats reached 92.9 ± 4.0%. When shallow and deep quadrats were combined, 30 sampling units reached a mean coverage of 96.4% in the Adriatic Sea and 90.0% in the Ligurian Sea, but only 88.7% in the Aegean Sea.

Richness estimators varied widely among combinations and were unstable for sites with a few sampling units or for single sites (e.g., Chao2=81.8 for a single Adriatic site with 28 observed taxa; Table 2), so they should be regarded as indicative lower bounds.

The ratio of novelty declined rapidly with the number of sampling units in all methods (Fig. 3). In belt transects, the mean ratio fell from 1 in the first unit to approximately 0.4 in the second and 0.1 from the fifth unit onwards (Fig. 3A). Photoquadrats showed a similar pattern, with mean values around 0.1–0.3 up to the seventh unit in shallow waters and below 0.1 from the sixth unit in deep waters (Fig. 3B-C). Visual quadrats retained higher novelty for longer, especially in deep waters, where the mean ratio was about 0.6-0.8 at the second unit and still around 0.2 at the fourth (Fig. 3D-F); in shallow waters, novelty was high in the Aegean and Ligurian Seas until the fifth unit (Fig. 3D). When shallow and deep quadrats were analysed in sequence, novelty rose again at the first deep sampling unit (quadrat 16; mean of approximately 0.30-0.40), indicating that the deep zones contributed taxa not recorded in shallow zones (Fig. 3F), but after the first quadrats assessed in the deep zone, the ratio of novelty decreased at 0.10 values.

**Figure 3.**
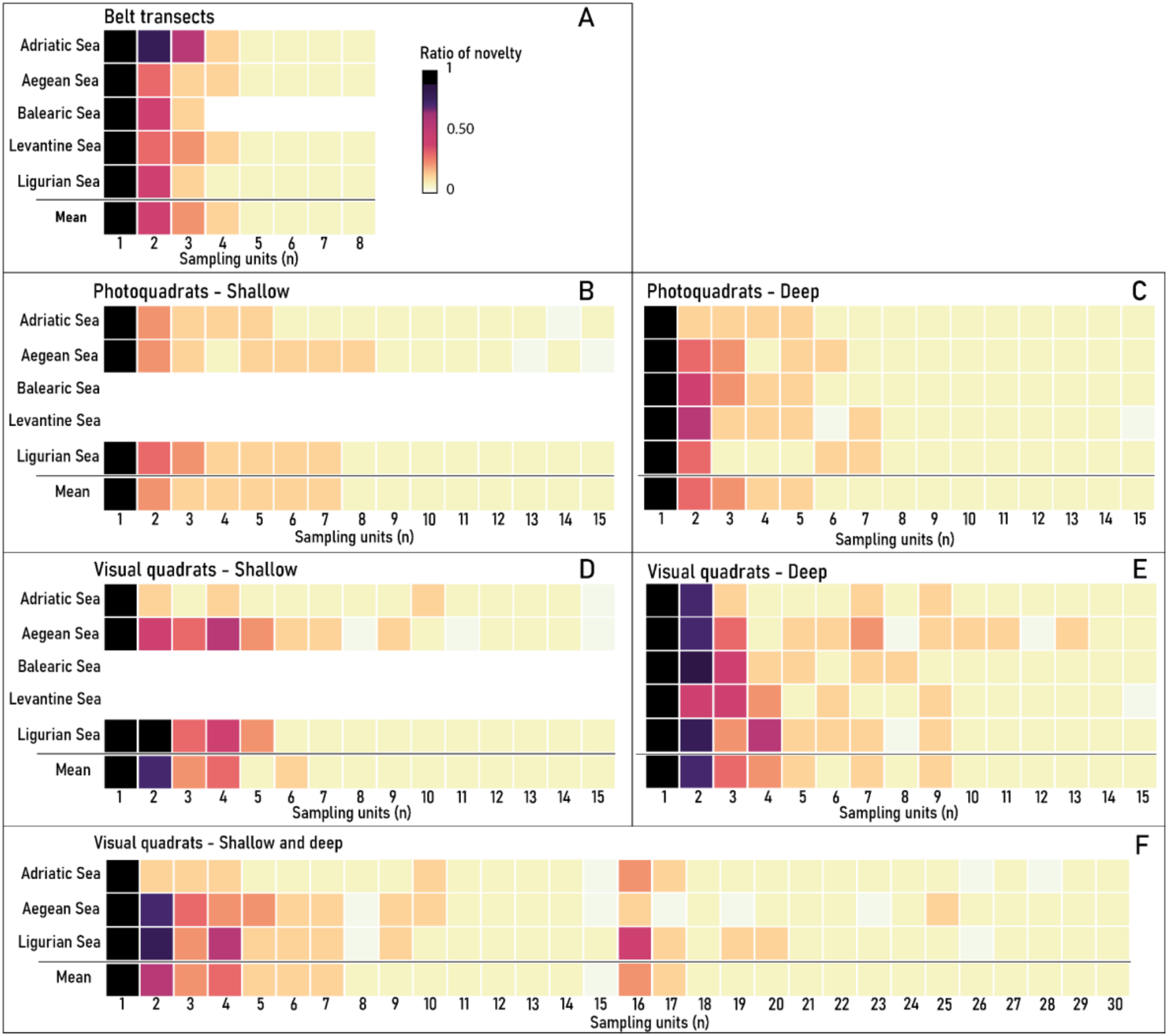
Ratio of novelty indicating new taxa in a sampling unit relative to all previous units of the site by region (alphabetical order) and sampling method: (A) 25 x 5 m belt transects; (B–C) 25 × 25 cm photoquadrats, shallow and deep; (D–F) 50 × 50 cm visual quadrats, shallow, deep and combined. Ratio of novelty values varies from 0 (no novelty in comparison to previous sampling units, all taxa had already been recorded) to 1 (maximum novelty, all taxa are new). Each cell indicates the mean value across sites, and the bottom rows are means across regions; white cells indicate no data.

Estimated sampling requirements increased with the targeted sample coverage and varied among sampling methods and regions (Table 3; Supplementary Fig. S6). We focused on 85% and 90% as operational coverage targets that could generally be evaluated through interpolation or limited extrapolation; results for 80% and 95% are provided in the sensitivity analysis. For belt transects, 85% coverage required between 3 and 6 sampling units across regions and 90% required between 4 and 9 (Table 3, Supplementary Material Fig. S6A). The effort carried out (eight belt transects in the Aegean and Ligurian Seas, and six to nine, median eight, in the Adriatic Sea) exceeded the mean requirement for 85% coverage in all three regions (Table 3, Supplementary Material Fig. S6A). For 90% coverage, the effort exceeded the mean requirement in the Aegean and Ligurian Seas (6 ± 2 and 6 ± 3 sampling units, respectively) but was nearly sufficient in the Adriatic Sea (mean requirement of 9 ± 5 sampling units). Mean observed coverage in the Balearic and Levantine Seas remained below 85% with three and four transects, respectively, indicating that additional replication would be needed on average.

**Table 3.** Sampling units required per site to reach 85% and 90% sample coverage (mean ± SD across sites), per region (alphabetical order) and sampling method for fish [F] (belt transects, 25 x 5 m), macroalgae [M] and encrusting invertebrates [EI] (photoquadrats, 25 × 25 cm) and other invertebrates [OI] (visual quadrats, 50 × 50 cm), in shallow, deep and pooled depth zones. A sampling unit is one belt transect, photoquadrat, or visual quadrat. Values above the sampling units sampled are extrapolated. NA means the sampling method was not applied.

| **METHOD** | **Sample coverage** | **Adriatic Sea** | **Aegean Sea** | **Balearic Sea** | **Levantine Sea** | **Ligurian Sea** |
|---|---|---|---|---|---|---|
| **Belt transect<br>[F]** | **85%** | 5 ± 2 | 4 ± 1 | 3 ± 1 | 6 ± 5 | 4 ± 1 |
|  | **90%** | 9 ± 5 | 6 ± 2 | 4 ± 1 | 7 ± 6 | 6 ± 3 |
| **Photoquadrats Shallow [M&EI]** | **85%** | 5 ± 2 | 6 ± 3 | NA | NA | 9 ± 9 |
|  | **90%** | 8 ± 3 | 11 ± 5 | NA | NA | 15 ± 12 |
| **Photoquadrats Deep [M&EI]** | **85%** | 4 ± 2 | 5 ± 3 | 5 ± 2 | 6 ± 2 | 6 ± 2 |
|  | **90%** | 6 ± 2 | 10 ± 6 | 9 ± 3 | 10 ± 6 | 10 ± 7 |
| **Visual quadrats Shallow [OI]** | **85%** | 5 ± 3 | 12 ± 4 | NA | NA | 17 ± 8 |
|  | **90%** | 9 ± 6 | 17 ± 5 | NA | NA | 27 ± 15 |
| **Visual quadrats Deep [OI]** | **85%** | 8 ± 3 | 21 ± 11 | 15 ± 7 | 9 ± 3 | 23 ± 15 |
|  | **90%** | 12 ± 4 | 29 ± 15 | 23 ± 12 | 12 ± 4 | 30 ± 21 |
| **Visual quadrats All depths [OI]** | **85%** | 8 ± 4 | 26 ± 20 | NA | NA | 19 ± 5 |
|  | **90%** | 13 ± 6 | 43 ± 35 | NA | NA | 36 ± 15 |

Photoquadrats required slightly more sampling units in shallow than in deep zones to achieve the target coverage levels. The estimated effort ranged from 5–9 and 8–15 sampling units in shallow zones, compared with 4–6 and 6–10 in deep zones, to reach 85% and 90% coverage, respectively (Table 3). The 15 sampling units collected were sufficient to reach 90% coverage in all regions based on mean estimates, although the requirement in shallow zones of the Ligurian Sea was at the upper limit (15 ± 12 sampling units), with high variability among sites (Table 3, Supplementary Material Fig. S6B–C). Conducting 10 sampling units was generally sufficient to achieve 85% sample coverage (regional mean estimate) in both shallow and deep zones across all regions. The sampling effort performed (15 sampling units) exceeded the mean effort required to reach this 85% coverage threshold in all regions.

Visual quadrats required considerably more sampling units than the sampling effort conducted to cover the thresholds. Estimated requirements ranged from 5 to 17 sampling units in shallow zones and 8–23 in deep zones to achieve 85% coverage, increasing from 9 to 27 and from 12 to 30 units, respectively, for 90% coverage. Specifically, in shallow zones, the highest requirements were found in the Ligurian Sea, whereas in deep zones, high requirements were also observed in the Aegean and Balearic Seas, with the highest values in the Ligurian Sea (Table 3, Supplementary Material Fig. S6D–E). The 15 sampling units collected were insufficient to achieve 85% coverage, based on mean estimates. When sampling units from both depth zones were combined, the estimated effort required to reach 85% coverage ranged from 8 to 26 (Table 3, Supplementary Material Fig. S6F). Many estimates exceeded the observed sampling effort and therefore relied on extrapolation, which should be interpreted with caution.

### 3.3. Precision of the sampling effort

Within-site compositional heterogeneity varied among the surveyed assemblages and sampling protocols, as quantified by the typical dissimilarity between sampling units (Fig. 4). For belt transects, the mean dissimilarity across all regions was approximately 0.60, with the Levantine Sea showing the highest and most variable values (mean of approximately 0.66; Fig. 4A). Photoquadrats showed lower mean dissimilarity (approximately 0.55 in both shallow and deep zones) than the other methods (Fig. 4B-C), with relatively homogeneous values among zones. In contrast, the visual quadrats showed the highest dissimilarity between sampling units, with overall means of approximately 0.71 in shallow zones, about 0.75 in deep zones, and about 0.76 when depth zones were combined (Fig. 4D-F). This pattern was driven mainly by the Aegean, Balearic and Ligurian Seas (mean values ranging from 0.74 to 0.86). At the same time, the Adriatic and Levantine Seas showed lower dissimilarity (mean values ranging from 0.56 to 0.65) (Fig. 4D–F).

**Figure 4.**
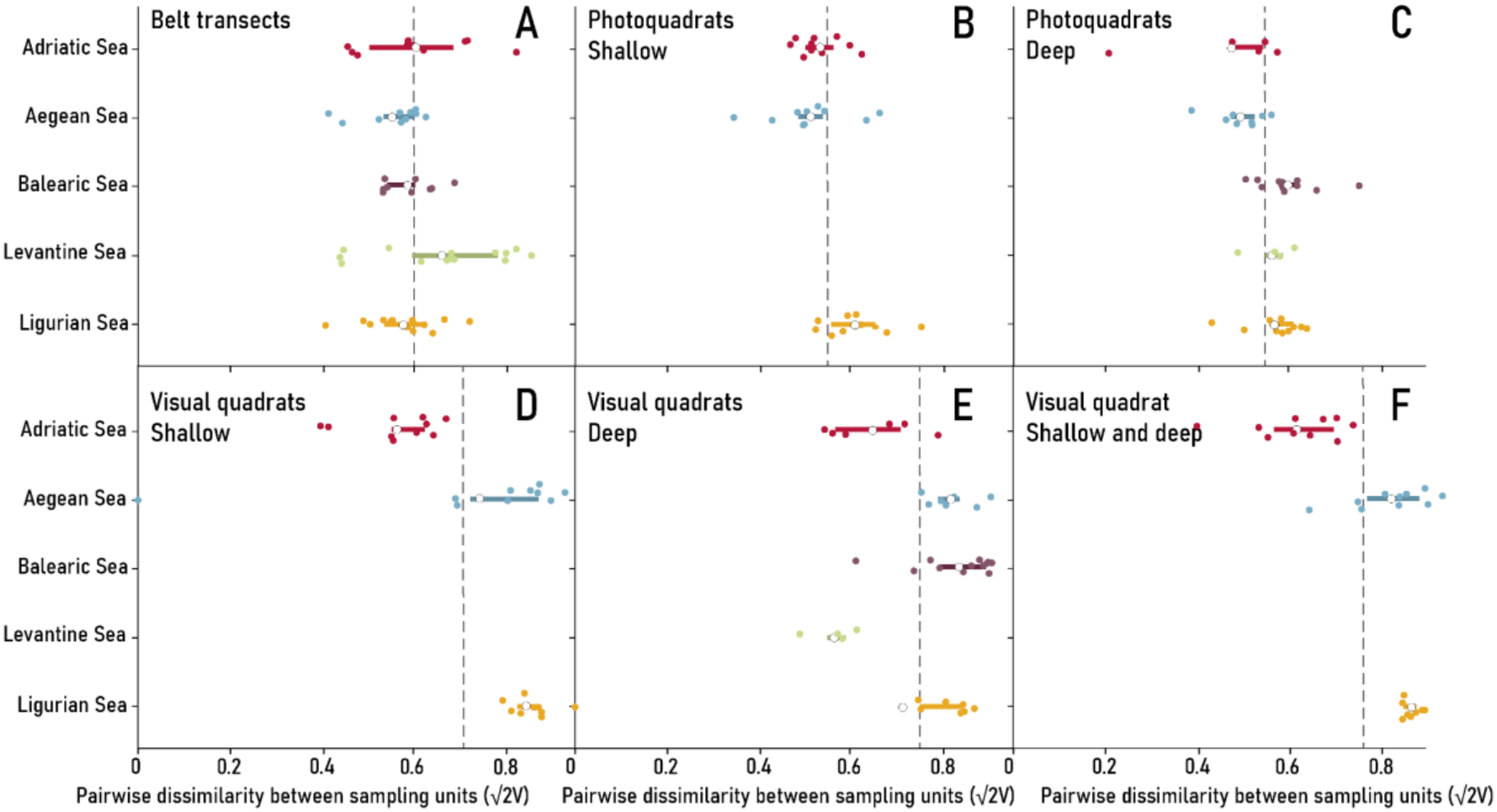
Pairwise dissimilarity between sampling units (√2V) estimated using Jaccard dissimilarity by region (alphabetical order) and sampling method: (A) 25 x 5 m belt transects; (B–C) 25 × 25 cm photoquadrats, shallow and deep; (D–F) 50 × 50 cm visual quadrats, shallow, deep and combined. Dots: individual sites; white circles: zone means; bars: interquartile ranges; dashed line: mean across all sites.

Under the selected relative-improvement criterion, sampling effort generally fell within the designated optimal range at approximately 7–10 units (Fig. 5). Beyond this range, each additional unit produced a relatively small improvement in MultSE. When comparing the real sampling effort with the simulated optimal effort, we observed that performing 8 belt transects fell within the optimal range, whereas in some zones, such as the Balearic and Levantine Seas, 3 and 4 belt transects, respectively, were insufficient (Supplementary Material Fig. S7). For photoquadrats and visual quadrats, where the actual sampling effort was commonly 15 sampling units, this effort exceeded the number of units required to achieve the desired level of sampling precision and was therefore redundant. The estimated optimal sampling effort generally ranged from 7 to 10 sampling units, reaching up to 11 in some sites (Supplementary Material Figs. S8-11).

**Figure 5.**
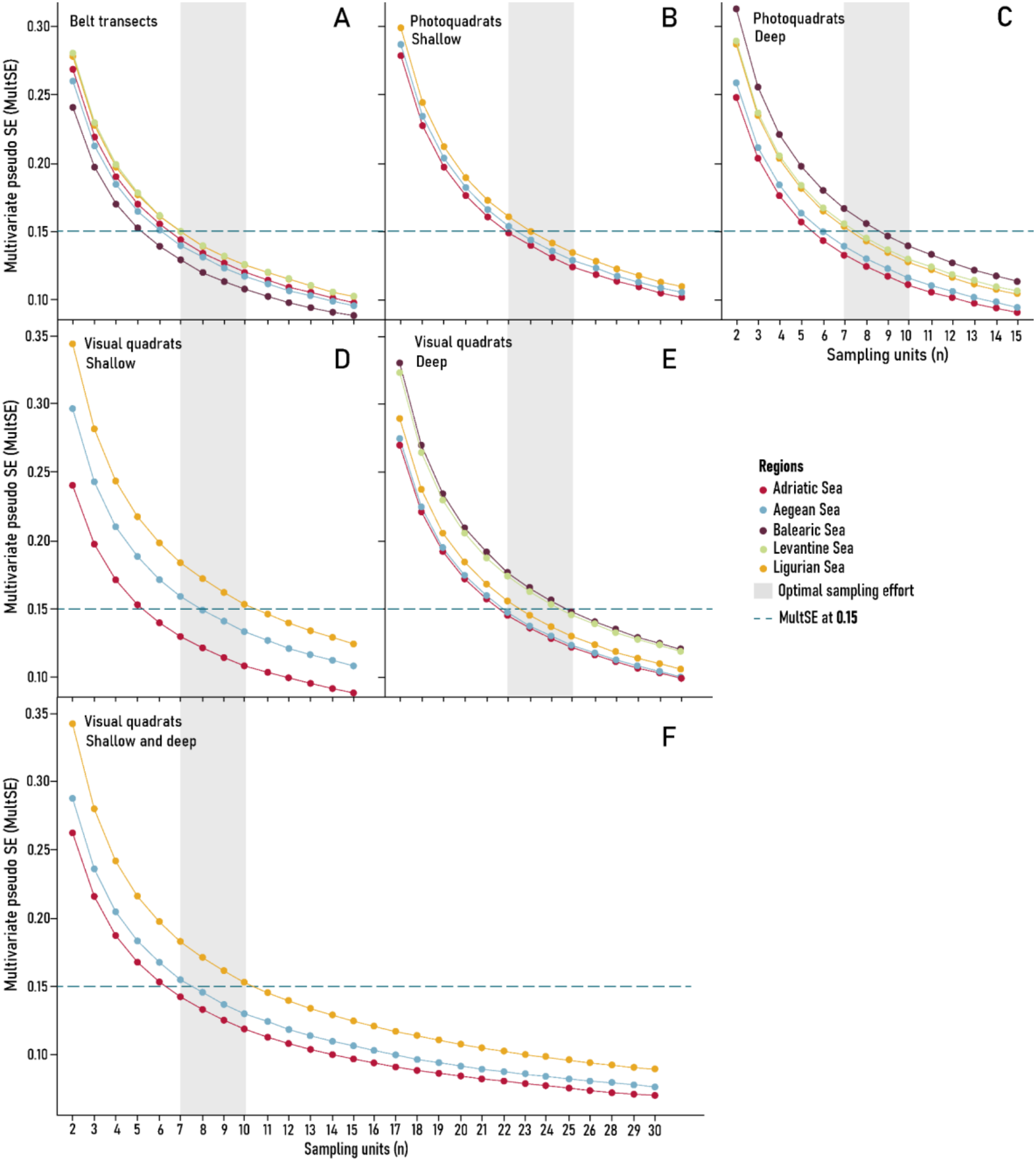
Precision of the sampling effort. Precision of the estimated community composition at each region (alphabetical order) based on the multivariate pseudo standard error (MultSE) as a function of the number of sampling units, by method and depth. Coloured dots and lines: sampling effort (i.e. sampling units) conducted per site across regions. Grey band: optimal effort (between 5 and 2.5% of marginal gain). Dashed line: upper threshold for MultSE at 0.15, adopted as the operational precision threshold.

Sampling effort sufficiency differed in the number of sampling units required across sampling methods (Fig. 5). For belt transects, 7 sampling units were already sufficient to achieve a sampling uncertainty below 0.15 (Fig. 5A). For photoquadrats, sampled in both the shallow and deep zones, at least 9 sampling units were required to achieve a sampling uncertainty below 0.15 across all regions (Fig. 5B-C). For visual quadrats, analysed both by depth zone separately and with all depth zones combined, at least 11 sampling units were required to achieve a sampling uncertainty below 0.15 in all regions (Fig. 5D-F).

## DISCUSSION

Underwater visual and photographic surveys play a key role in monitoring shallow rocky reefs, yet our literature analyses showed that sampling methods and the number of sampling units vary widely across the Mediterranean Sea. This demonstrates the lack of harmonised protocols for the assessment of biodiversity change across the region. A minimum common dataset collected with standardised methods and protocols would allow marine scientists and managers to detect changes across large spatial and temporal scales and the uptake of relevant actions for the conservation of native biodiversity in the Mediterranean Sea. Through pilot surveys across five Mediterranean regions and analyses of sample coverage and multivariate precision, we provide recommendations for within-site replication to characterise taxonomic composition. While local adaptation of the protocols might be necessary to address specific research or management questions, a minimum number of sampling units should be maintained, and protocols should remain comparable. These criteria pointed to a minimum of 7–8 belt transects (25 x 5 m) for fish and 10 photoquadrats (25 × 25 cm) per depth zone for macroalgae and encrusting invertebrates, whereas visual quadrats (50 × 50 cm) required a minimum of 30 sampling units integrating both depth zones.

To collect fish-diversity data, our literature analysis showed that belt transects of 25 m x 5 m, following the protocol described by Harmelin-Vivien et al. (1985), were the most widely adopted sampling method in the Mediterranean Sea for rocky reefs. The number of replicate fish transects reported in the literature varies greatly, impacting the reliability and statistical robustness of related baseline or ecological monitoring studies. Although previous large-scale Mediterranean studies, such as Sala et al. (2012), have employed three replicate transects per sampling station, our analysis indicated that a minimum of 7–8 belt transects may be required to achieve an optimal balance between sampling taxa coverage and sampling effort efficiency for capturing fish diversity estimates. While 7-8 belt transects had a great capability of capturing taxa, the precision of the sampling effort and the variability between sampling units showed high sampling uncertainty below seven belt transects. These differences in replication should be interpreted in relation to the objectives and spatial scales of the respective studies. While lower replication may be sufficient to identify broad ecological patterns across multiple locations, it may provide insufficient precision for detecting relatively small changes in fish composition at individual sites over time (Jones et al., 2015; Bruneel et al., 2022). Increasing the number of transects can improve the representation of within-site spatial variability, reduce the influence of individual observations and decrease uncertainty around estimates of fish assemblage diversity (Irigoyen et al., 2013; Montes et al., 2021). This is particularly relevant in Mediterranean rocky reef ecosystems, where fish communities can exhibit considerable spatial heterogeneity (García-Charton et al., 2004; Cecapolli et al., 2024). Indeed, more recent studies conducted in Mediterranean rocky reef habitats have adopted higher replication levels, including 8–12 transects per site (e.g., Di Franco et al., 2021). Therefore, adopting 7–8 transects per sampling site may provide a more robust basis for long-term monitoring and the detection of ecological changes, provided that the proposed replication achieves the required statistical power for the indicators under investigation and management purposes.

As demonstrated by our literature review, a wide range of methods and sampling approaches have been used to assess macroalgal communities and encrusting invertebrates in shallow infralittoral rocky habitats, ranging from destructive scraping techniques to non-destructive visual assessments and photographic methods. Among these sampling methods, photoquadrats were the most commonly reported approach, although their quadrat size and sampling effort (i.e., number of sampling units sampled) varied widely. This method offers the advantage of providing permanent records of benthic assemblages, allowing subsequent examination and re-analysis of samples (Trygonis and Sini, 2012). However, it also involves additional post-fieldwork processing, particularly image analysis, which can be time-consuming and is highly dependent on image quality (Magorrian and Service, 1998). Rather than the choice of sampling method, the sampling design, particularly quadrat size, can be a main factor in the ability to detect differences in shallow rocky reef communities. Small quadrats (e.g., 25 × 25 cm) facilitate the acquisition of high-resolution images, improving the identification of organisms and the estimation of percentage cover. In this regard, Parravicini et al. (2009) showed that differences between photographic and visual assessments were largely related to sampling unit size rather than to the method itself, highlighting the importance of considering the sampled area when comparing approaches. In addition, determining an appropriate level of replication is essential to obtain representative estimates of macroalgal and encrusting invertebrate cover, particularly in Mediterranean rocky reef ecosystems, where benthic assemblages may exhibit considerable spatial heterogeneity. Previous studies have adopted different levels of replication depending on their sampling objectives, ranging from five photoquadrats per sampling station in studies aiming to assess specific pressures within a relatively restricted geographic area (Bulleri et al., 2016a,b) to 44 photoquadrats per location for the assessment of rocky reef community status in the Aegean Sea (Sini et al., 2017; Savin et al., 2023). In our study, the sampling assessment indicated that 10 photoquadrats (25 x 25 cm), conducted in shallow and deep zones (overall 20 photoquadrats across depths), provided sufficient replication to characterise macroalgal and encrusting invertebrate composition. This sampling effort was therefore considered appropriate for capturing the main patterns of spatial variability while maintaining a practical balance between taxonomic coverage, sampling precision and fieldwork efficiency. Nevertheless, the optimal sampling effort ultimately depends on the objectives of the assessment. For instance, a sampling design intended to detect subtle anthropogenic impacts or small-scale spatial changes, for which higher replication can improve the representation of local variability and the ability to identify ecological differences (Benedetti-Cecchi, 2001; Gallon et al., 2013; Heery et al., 2026).

For macroinvertebrates other than the encrusting ones, our literature analyses found an even greater diversity of sampling approaches. The methods used, as well as the size and number of sampling units, varied according to study objectives and the life habits of the target species (e.g., mobility level, size, spatial distribution patterns). Visual quadrats are among the most frequently used methods for assessing sea urchin populations in the Mediterranean Sea (e.g., Guidetti et al. 2003; Giakoumi et al., 2012; Labbé-Bellas et al., 2016). For other invertebrates, however, visual assessments have several limitations, as they are time-consuming underwater (but post-dive processing time is minimal), and species identification largely depends on the observer’s taxonomic expertise (Meese and Tomich, 1992; Benedetti-Cecchi et al., 1996; Sant et al., 2017). Depending on the size of the sampling unit, they may also fail to adequately represent taxa that are large relative to the sampling unit (e.g., large sponges of the genus *Sarcotragus*), or species with non-uniform spatial distribution patterns (Benedetti-Cecchi et al., 1996; Bianchi et al., 2004). Despite these limitations, visual quadrats may be more effective than photoquadrats for recording macroinvertebrates that are difficult to identify from pictures or are hidden beneath dense canopy or rocks. Photoquadrats also tend to use smaller sampling units to capture greater taxonomic detail, making them even less suitable for recording large macroinvertebrates. Consequently, visual assessments may be more adequate to acquire data on macroinvertebrate species but require larger sampling units than photoquadrats to provide a representative characterisation of their assemblages (Parravicini et al., 2009). Herein, we chose the quadrat size of 50 x 50 cm, which is commonly used for sea urchin community assessment (e.g., Giakoumi et al., 2012; Sala et al., 2012) and relatively easy to manipulate underwater. Determining an appropriate level of replication for obtaining representative estimates of sea urchins and other macroinvertebrates on Mediterranean rocky reefs appeared to be challenging, as species composition varies across depth gradients and exhibits considerable small-scale spatial heterogeneity. Our initial sampling effort of 15 visual quadrats per depth zone was considered insufficient to adequately characterise macroinvertebrate assemblages between shallow and deeper zones. In contrast, a total of 30 quadrats distributed across the two depth zones provided sufficient sampling effort to characterise at least 85% of the assemblages at the study-site level. This was supported by the proportion of new species recorded between shallow and deeper areas, suggesting that most observations in the deep zone were already recorded in the shallow, providing an adequate representation of the species encountered across the surveyed depth range. Nevertheless, this pooled sampling effort should not be interpreted as providing sufficient replication for independent comparisons between depth zones. Where depth-specific patterns are of interest, sampling effort should be evaluated separately for each zone, taking into account differences in species richness, abundance, biomass, and spatial variability (Nikolaou et al., 2023; Antoniadou et al., 2026). Alternative methods that cover larger areas per sampling unit, such as visual transects, the second most commonly used approach for macroinvertebrates in our literature review, integrate small-scale patchiness over a larger surface (Sala et al., 2012; La Mesa et al., 2025) and could therefore reduce the number of sampling units needed, since unit size strongly conditions replication (Parravicini et al., 2009). These alternatives were not evaluated here, and their size, replication, and time efficiency should be assessed before they are recommended.

Our results should be interpreted in light of some methodological limitations. First, the number of sampling units available for some regions was relatively low (three and four belt transects in the Balearic and Levantine Seas, respectively), which may have increased uncertainty in richness estimates, particularly when extrapolating beyond the observed sampling effort. Furthermore, these analyses were based on presence–absence data and therefore did not account for differences in species abundance or dominance. In addition, the precision criterion was based on a predefined threshold (MultSE ≤ 0.15) and simulations derived from the available pilot data; consequently, the estimated sampling effort may differ depending on the selected threshold and the characteristics of the communities surveyed. Finally, sampling was conducted during a single survey campaign within each region, preventing the assessment of seasonal variability in community composition and structure. Nevertheless, evaluating multiple assemblages across five Mediterranean regions under realistic field constraints provides a geographically broad and practical basis for planning comparable surveys and refining replication requirements as further monitoring data become available.

Building on these results, our study provides a basis for sampling and collecting a minimum common dataset across Mediterranean shallow rocky reefs, ensuring consistency among three sampling effort assessment criteria. Based on our results, this protocol should include at least 7– 8 belt transects per site, approximately 10 photoquadrats per depth zone, and 30 visual quadrats per site. In areas characterised by higher macroinvertebrate heterogeneity and monitoring objectives that require analysis of such data per depth zone, more than 15 visual quadrats should be employed. In addition, sampling effort should be reported alongside estimates of sampling coverage to facilitate comparisons among studies and monitoring programmes. Standardized labels should be used for naming and classifying species whose identification is uncertain when assessed visually or photographically. The number of replicates proposed herein should not be regarded as universal sampling thresholds for collecting data that can answer any monitoring question. Their implementation should be adapted to local ecological conditions and monitoring objectives, with particular consideration given to temporal replication and statistical power when the aim is to detect relatively subtle ecological changes due to anthropogenic impacts.

## ACKNOWLEDGEMENTS

This work was funded by BiodivERsA+, the European Biodiversity Partnership under the 2022-2023 BiodivMon joint call for research proposals, co-funded by the European Commission, MUR (Italian Ministry of Education, Universities and Research), GSRI (Greek General Secretariat for Research and Innovation, FB (Spanish Biodiversity Foundation), the Croatian Institute Ruđer Bošković, and the Israel Oceanographic & Limnological Research Institute, for the project CAMBioMed (Coordinated and Adaptive Monitoring of Biodiversity change across Mediterranean rocky ecosystems).

