## Supplementary Material for "Sampling effort in shallow rocky reef monitoring: from current practice to sampling recommendations for fish, macroalgae and macroinvertebrates"

**Table S1.** Location of the sampling sites in the five regions (alphabetical order) monitored and the sampling methods applied at each site. Coordinates are given in decimal degrees (WGS84). An "x" indicates that the method was used at that site. PQ = photoquadrat; VQ = Visual quadrat; shallow and deep refer to the two depth zones sampled at each site; Lat = latitude; Lon = Longitude.

| **Region** | **Area** | **Sites** | **Sampling methods** | | | | | **Lat** | **Lon** |
| --- | --- | --- | --- | --- | --- | --- | --- | --- | --- |
|  |  |  | **Belt Transect** | **PQ Shallow** | **PQ Deep** | **VQ shallow** | **VQ deep** |  |  |
| **Adriatic Sea** | **Gustinja** | 1 | x | x |  | x |  | 45.0218 | 13.6991 |
|  | **Faborso** | 2 | x | x |  | x |  | 45.1194 | 13.6144 |
|  | **Figarola** | 3 | x | x | x | x | x | 45.0934 | 13.6189 |
|  | **Muca** | 4 | x | x | x | x | x | 45.0957 | 13.6290 |
|  | **Banjole** | 5 | x | x | x | x | x | 45.0737 | 13.6105 |
|  | **Sv. Katarina** | 6 | x | x |  | x |  | 45.0762 | 13.6264 |
|  | **Sv. Ivan** | 7 | x | x | x | x | x | 45.0477 | 13.6201 |
|  | **Kuvi** | 8 | x | x | x | x | x | 45.0658 | 13.6479 |
|  | **Sv. Juraj** | 9 | x | x |  | x |  | 45.1470 | 13.5955 |
|  | **Petalon** | 10 | x | x | x | x | x | 45.1415 | 13.5965 |
| **Aegean Sea** | **Kea** | 1 | x | x | x | x | x | 37.5306 | 24.30593 |
|  | **Kea** | 2 | x | x | x | x | x | 37.5712 | 24.35436 |
|  | **Kea** | 3 | x | x | x | x | x | 37.6638 | 24.4034 |
|  | **Kea** | 4 | x | x | x | x | x | 37.6859 | 24.34445 |
|  | **Kythnos** | 5 | x | x | x | x | x | 37.2997 | 24.37268 |
|  | **Kythnos** | 6 | x | x | x | x | x | 37.4762 | 24.42032 |
|  | **Serifos** | 7 | x | x |  | x |  | 37.1636 | 24.52507 |
|  | **Serifos** | 8 | x | x | x | x | x | 37.1481 | 24.42655 |
|  | **Serifos** | 9 | x | x |  | x |  | 37.1907 | 24.53402 |
|  | **Serifos** | 10 | x | x | x | x | x | 37.1239 | 24.47895 |
| **Balearic Sea** | **Cap de Creus** | 1 | x |  | x |  | x | 42.2453 | 3.231 |
|  | **Cap de Creus** | 2 | x |  | x |  | x | 42.2471 | 3.2373 |
|  | **Cap de Creus** | 3 | x |  | x |  | x | 42.3126 | 3.3105 |
|  | **Cap de Creus** | 4 | x |  | x |  | x | 42.2919 | 3.3075 |
|  | **Cap de Creus** | 5 | x |  | x |  | x | 42.3325 | 3.2796 |
|  | **Cap de Creus** | 6 | x |  | x |  | x | 42.3235 | 3.3085 |
|  | **El Montgó** | 7 | x |  | x |  | x | 42.1003 | 3.1855 |
|  | **El Montgó** | 8 | x |  | x |  | x | 42.0959 | 3.1886 |
|  | **El Montgó** | 9 | x |  | x |  | x | 42.0873 | 3.1948 |
|  | **El Montgó** | 10 | x |  | x |  | x | 42.0845 | 3.1971 |
|  | **El Montgó** | 11 | x |  | x |  | x | 42.0733 | 3.2045 |
|  | **El Montgó** | 12 | x |  | x |  | x | 42.0668 | 3.2102 |
|  | **El Montgó** | 13 | x |  | x |  | x | 42.1067 | 3.174316 |
| **Levantine Sea** | **Achziv kanion** | 1 | x |  |  |  | x | 33.0516 | 35.0862 |
|  | **Achziv kanion** | 2 | x |  |  |  | x | 33.056 | 35.08965 |
|  | **Achziv Segavion** | 3 | x |  |  |  | x | 33.0448 | 35.08234 |
|  | **Achziv Segavion** | 4 | x |  |  |  | x | 33.0455 | 35.08649 |
|  | **Achziv Shachaf** | 5 | x |  |  |  | x | 33.0734 | 35.09605 |
|  | **Achziv Shachaf** | 6 | x |  |  |  | x | 33.0728 | 35.09297 |
|  | **Achziv Tekhelet** | 7 | x |  |  |  |  | 33.0791 | 35.09256 |
|  | **Achziv Tekhelet** | 8 | x |  |  |  |  | 33.0806 | 35.09485 |
|  | **Shikmona** | 9 | x |  |  |  |  | 32.8498 | 34.95097 |
|  | **Shikmona** | 10 | x |  | x |  | x | 32.8436 | 34.94547 |
|  | **Shikmona** | 11 | x |  |  |  |  | 32.8436 | 34.94547 |
|  | **Shikmona** | 12 | x |  |  |  |  | 32.8228 | 34.95162 |
|  | **Shikmona** | 13 | x |  | x |  | x | 32.8232 | 34.94308 |
|  | **Shikmona** | 14 | x |  | x |  |  | 32.8173 | 34.94225 |
|  | **Shikmona** | 15 | x |  | x |  |  | 32.8499 | 34.96819 |
|  | **Shikmona** | 16 | x |  |  |  |  | 32.8375 | 34.96856 |
| **Ligurian Sea** | **Capraia** | 1 | x | x | x | x | x | 43.0706 | 9.826944 |
|  | **Capraia** | 2 | x | x | x | x | x | 43.0503 | 9.801667 |
|  | **Capraia** | 3 | x | x | x | x | x | 43.0553 | 9.801944 |
|  | **Capraia** | 4 | x |  |  | x | x | 43.0378 | 9.797778 |
|  | **Capraia** | 5 | x |  |  | x | x | 43.0247 | 9.791667 |
|  | **Capraia** | 6 | x |  |  | x | x | 43.0161 | 9.796111 |
|  | **Capraia** | 7 | x |  |  | x | x | 43.0089 | 9.8 |
|  | **Capraia** | 8 | x |  |  | x | x | 43.0064 | 9.804444 |
|  | **Livorno** | 9 | x | x | x |  |  | 10.3056 | 10.19361 |
|  | **Livorno** | 10 | x | x | x |  |  | 43.4889 | 10.31889 |
|  | **Livorno** | 11 | x | x | x |  |  | 43.505 | 10.30556 |
|  | **Livorno** | 12 | x | x | x |  |  | 43.49 | 10.3235 |
|  | **Livorno** | 13 | x | x | x |  |  | 43.4561 | 10.3689 |
|  | **Livorno** | 14 | x | x | x |  |  | 43.5225 | 10.31114 |

**Figure S1.** Interpolated (solid) and extrapolated (dashed) species richness accumulation curves per site and region (alphabetical order) for 25 x 5 m belt transects. Extrapolation extends to twice the sampled units. Colours indicate sites within the sampling region.

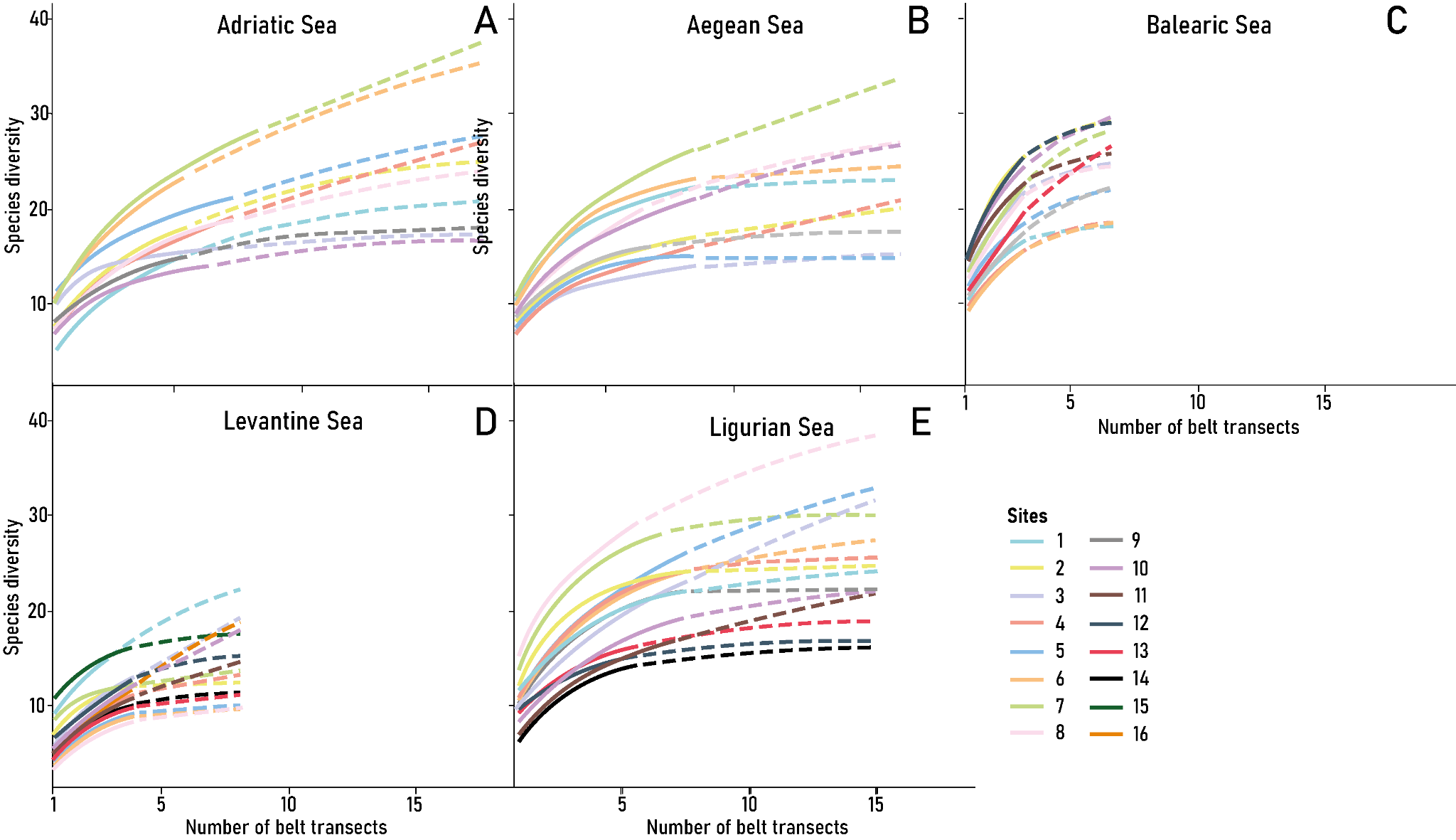

**Figure S2.** Interpolated (solid) and extrapolated (dashed) species richness accumulation curves per site and region (alphabetical order) for 25 x 25 cm photoquadrats conducted in the shallow depth zone. Extrapolation extends to twice the sampled units. Colours indicate sites within the sampling region.

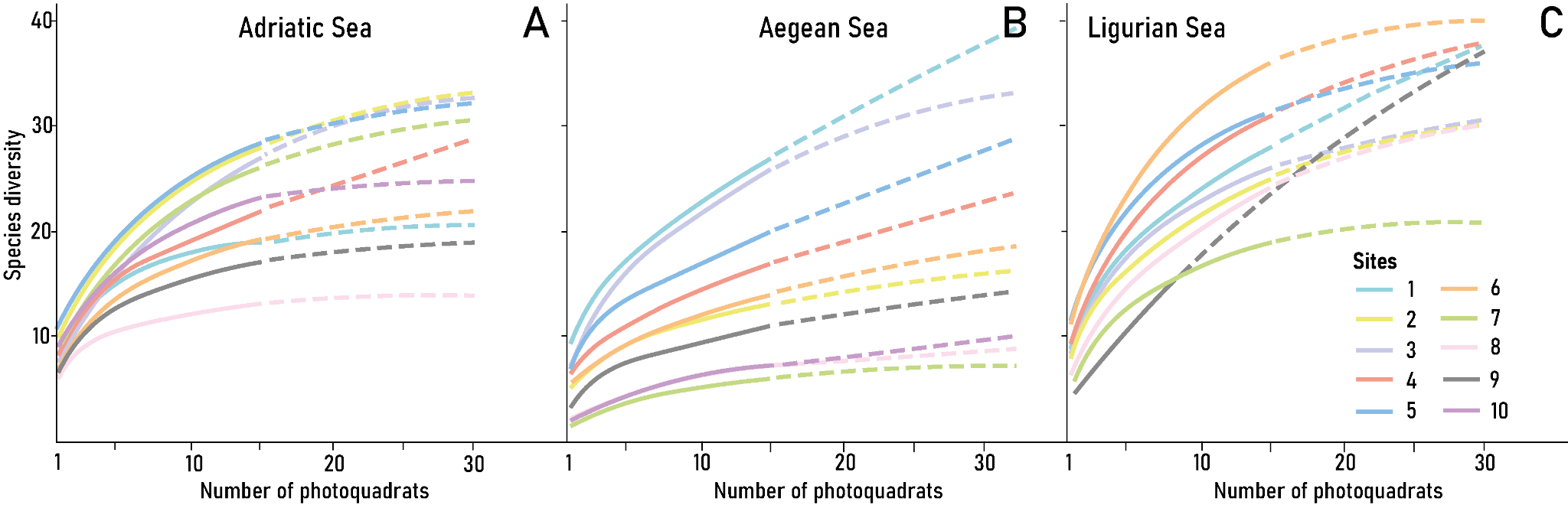

**Figure S3.** Interpolated (solid) and extrapolated (dashed) species richness accumulation curves per site and region (alphabetical order) for 25 x 25 cm photoquadrats conducted in the deep depth zone. Extrapolation extends to twice the sampled units. Colours indicate sites within the sampling region.

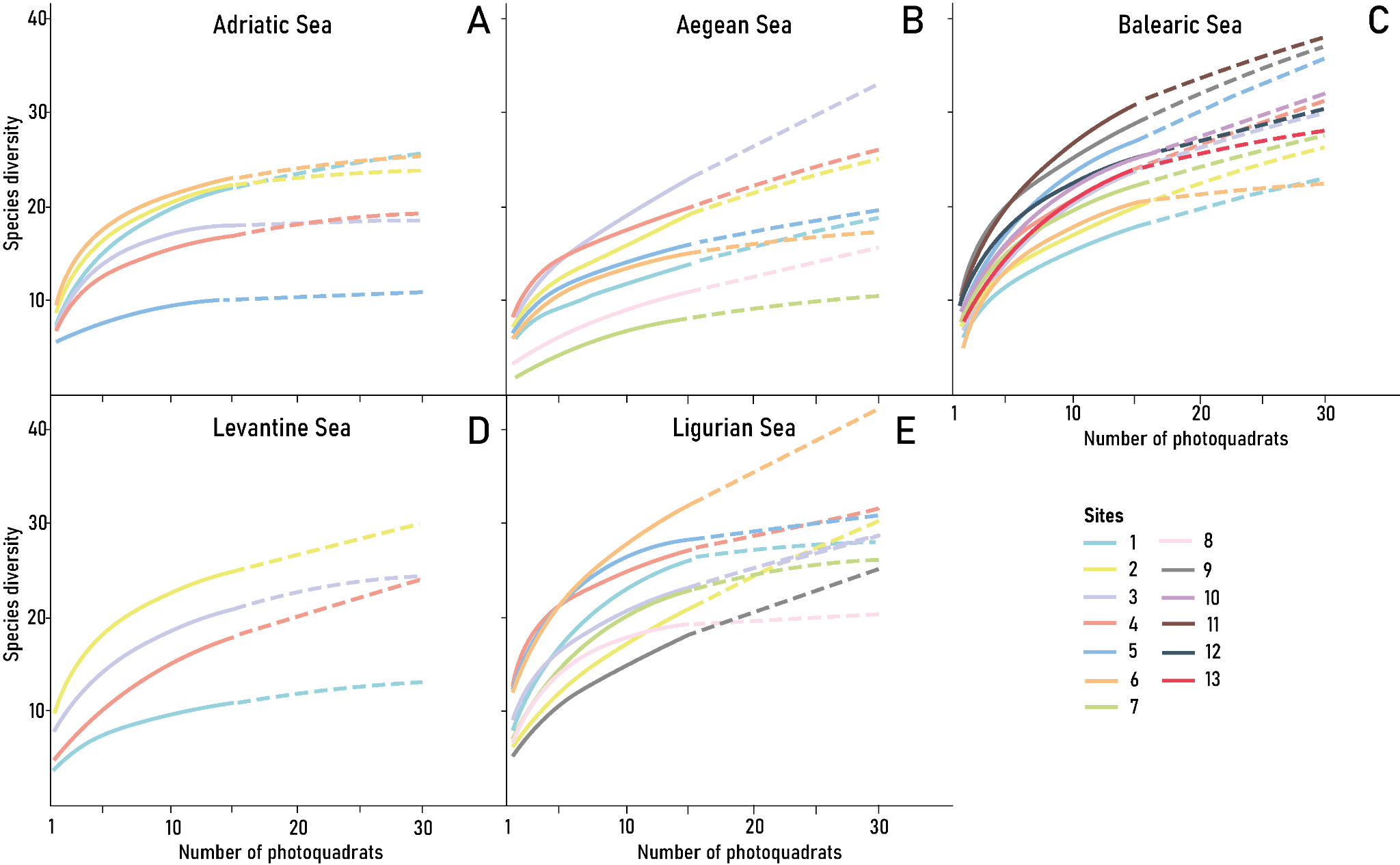

**Figure S4.** Interpolated (solid) and extrapolated (dashed) species richness accumulation curves per site and region (alphabetical order) for 50 x 50 visual quadrats conducted in the shallow depth zone. Extrapolation extends to twice the sampled units. Colours indicate sites within the sampling region.

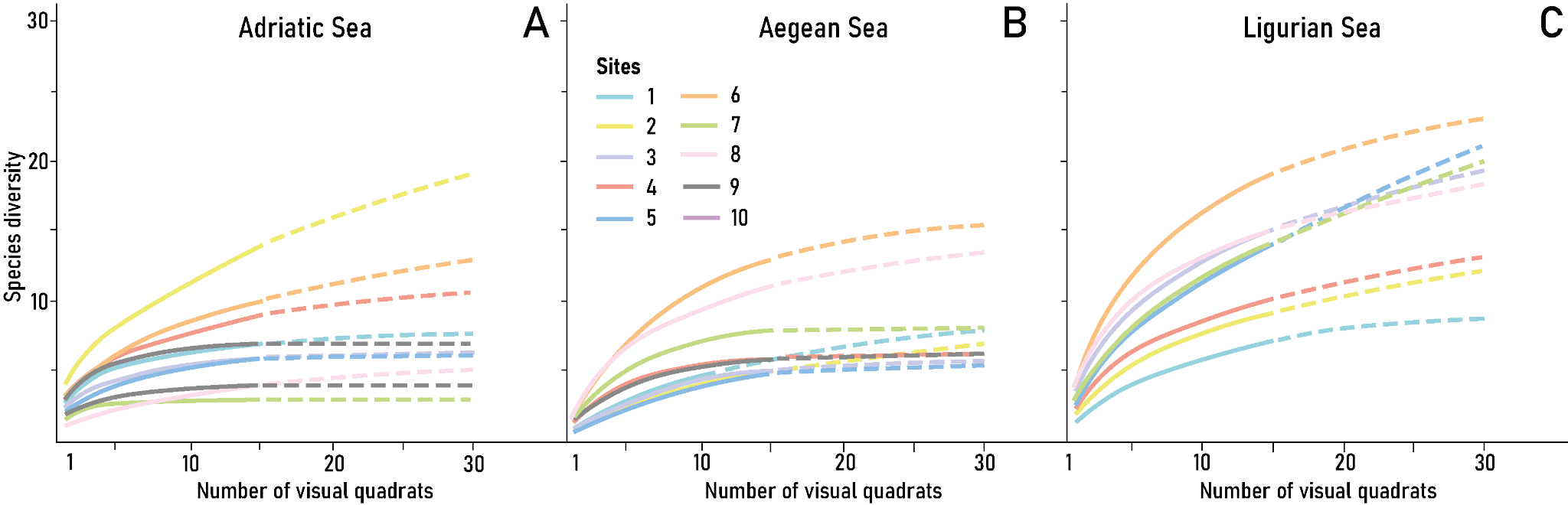

**Figure S5.** Interpolated (solid) and extrapolated (dashed) species richness accumulation curves per site and region (alphabetical order) for 50 x 50 visual quadrats conducted in the deep depth zone. Extrapolation extends to twice the sampled units. Colours indicate sites within the sampling region.

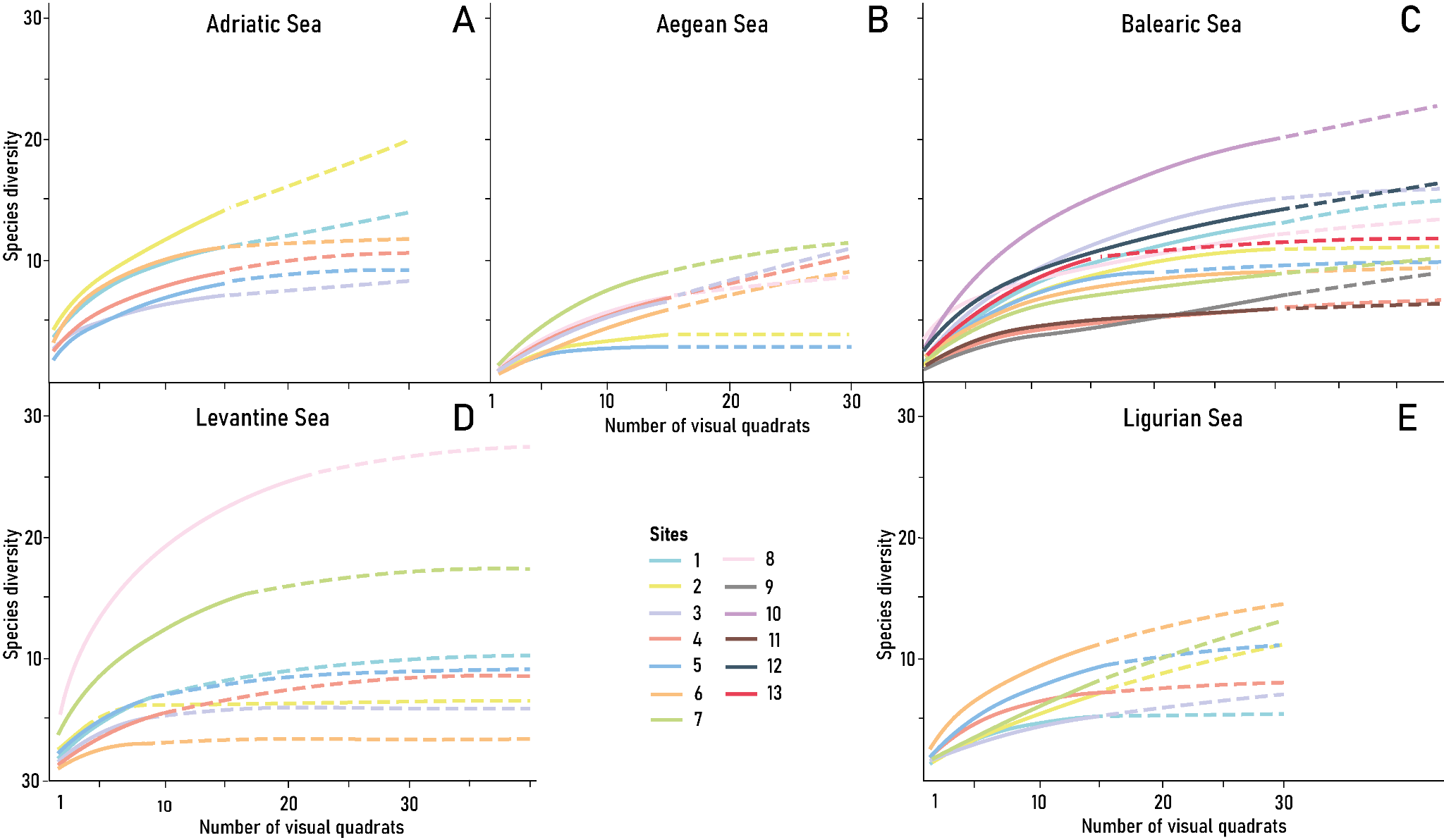

**Figure S6.** Sensitivity of sampling effort to different sample coverage thresholds across sampling methods and regions (alphabetical order). Stacked bars represent the mean number of sampling units required to reach 80%, 85%, 90%, and 95% sample coverage. Dark dots indicate the sampling effort actually performed (mean number of sampling units sampled), and vertical error bars represent the range of the sampling effort conducted. Results are shown separately for (A) belt transects, (B) shallow photoquadrats, (C) deep photoquadrats, (D) shallow visual quadrats, (E) deep visual quadrats, and (F) visual quadrats combining shallow and deep habitats.

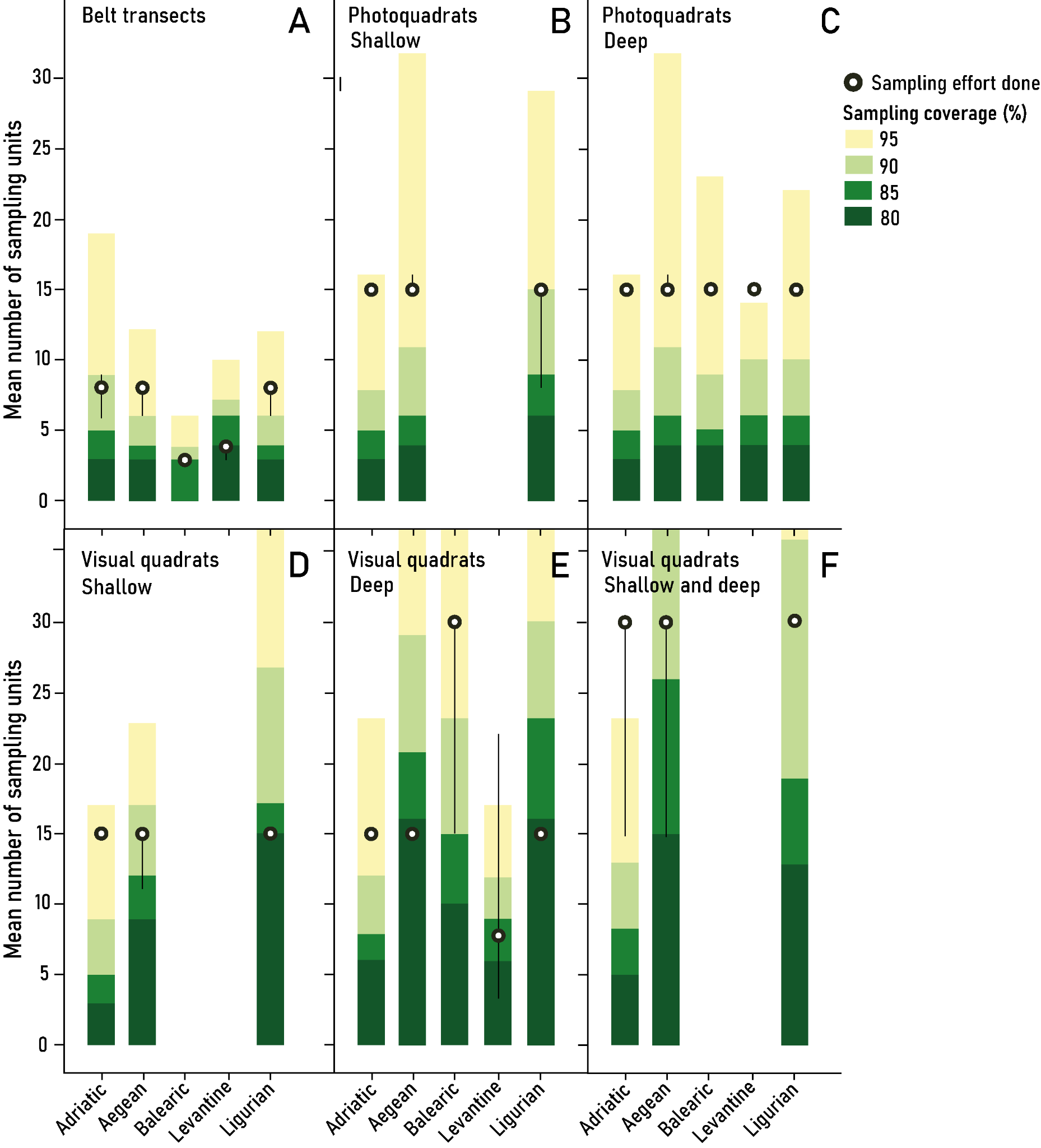

**Figure S7.** Sampling effort at each site compared with effort classified by SSP (Guerra-Castro et al., 2021) for 25 x 5 m belt transects in the five regions. Each panel is a region and each row a site. Bars show the number of transects classified as sub-optimal (gain in precision per additional transect of 10–5 percentage points of the multivariate pseudo standard error, MultSE, at two transects) and optimal (5–2.5 points) at each site, and real effort carried out (black circles).

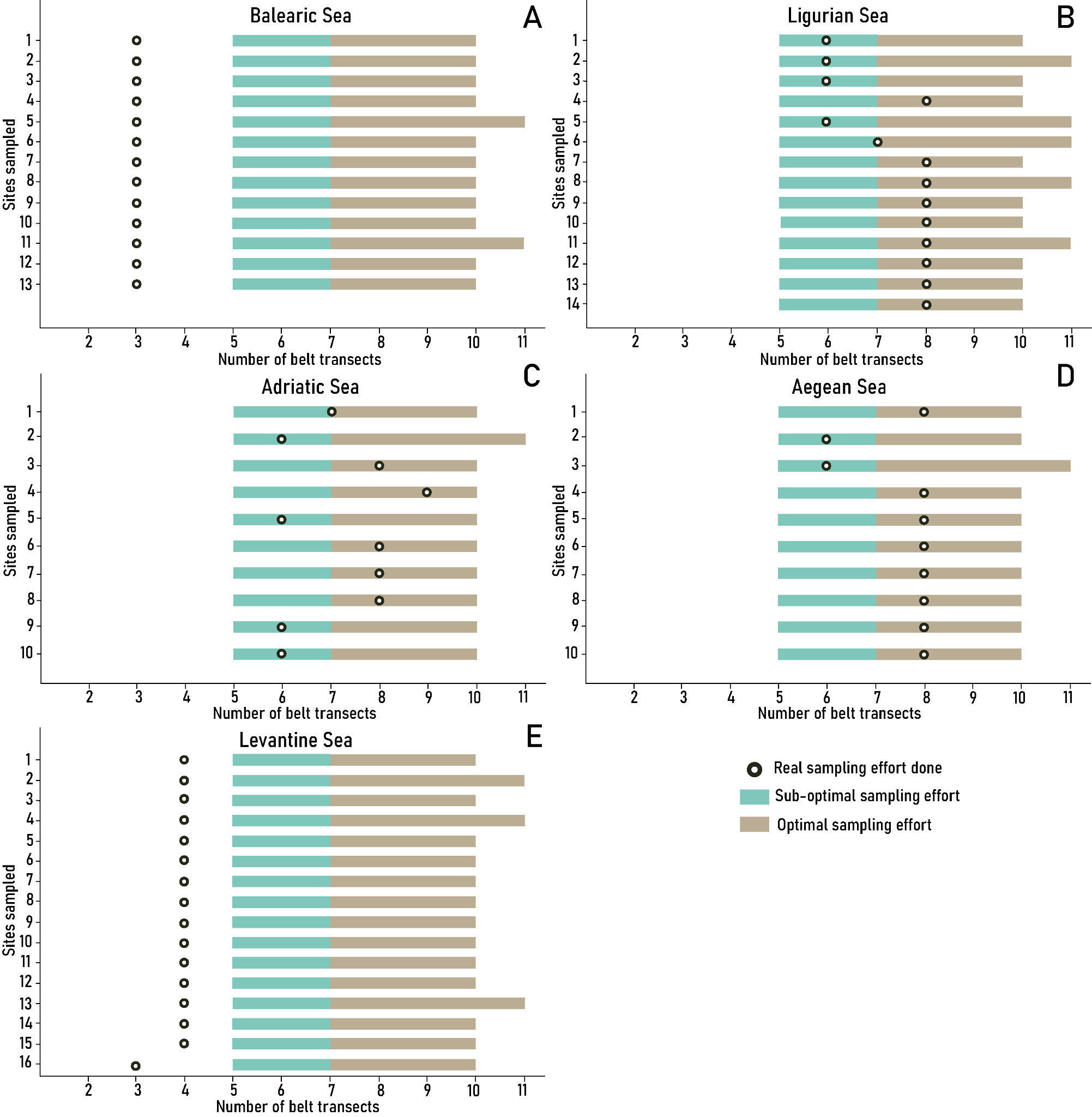

**Figure S8.** Sampling effort at each site compared with effort classified by SSP (Guerra-Castro et al., 2021) for 25 x 25 cm photoquadrats in the shallow-depth zone across three regions. Each panel is a region and each row a site. Bars show the number of transects classified as sub-optimal (gain in precision per additional transect of 10–5 percentage points of the multivariate pseudo standard error, MultSE, at two transects) and optimal (5–2.5 points) at each site, and real effort carried out (black circles).

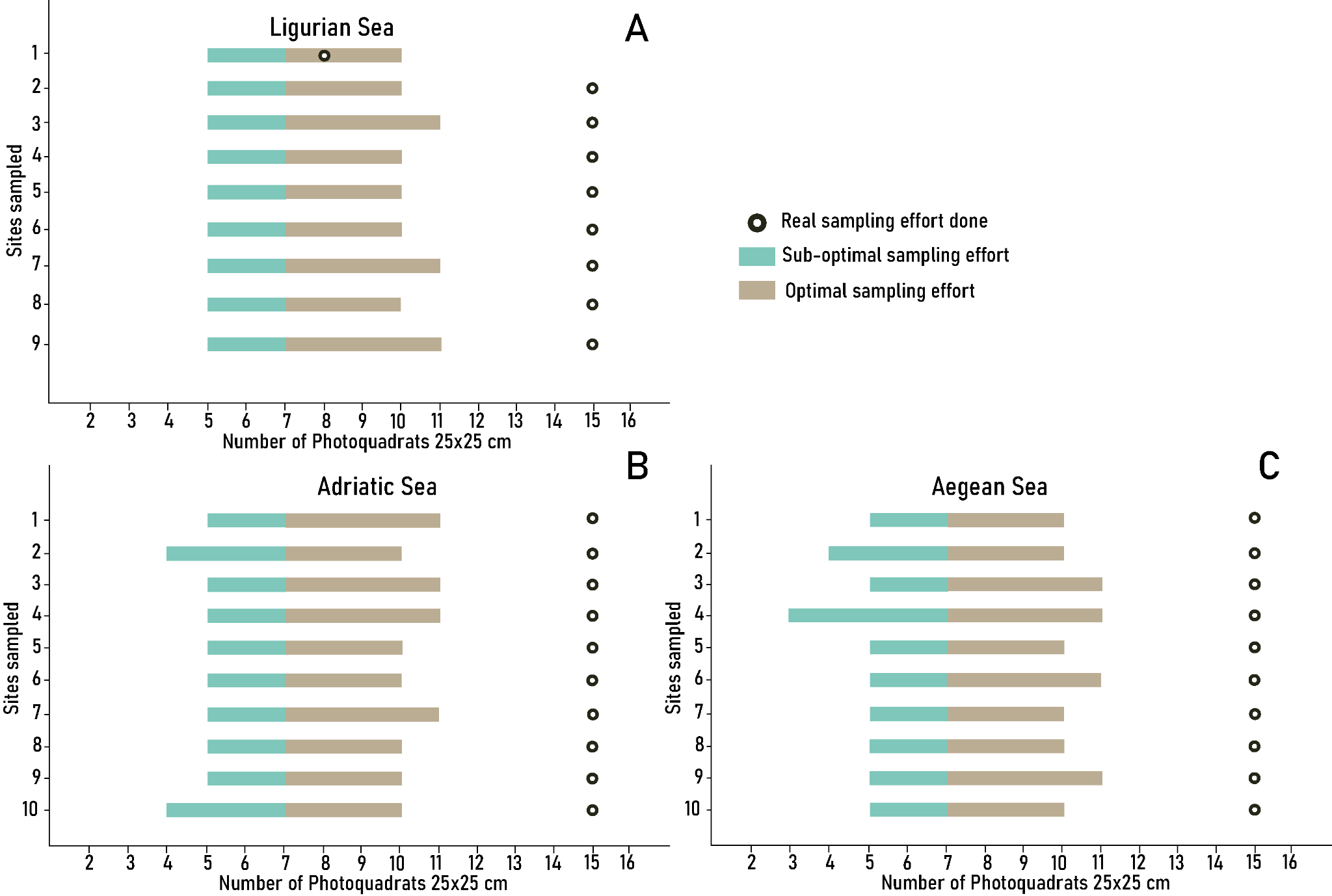

**Figure S9.** Sampling effort at each site compared with effort classified by SSP (Guerra-Castro et al., 2021) for 25 x 25 cm photoquadrats in the deep-depth zone across three regions. Each panel is a region and each row a site. Bars show the number of transects classified as sub-optimal (gain in precision per additional transect of 10–5 percentage points of the multivariate pseudo standard error, MultSE, at two transects) and optimal (5–2.5 points) at each site, and real effort carried out (black circles).

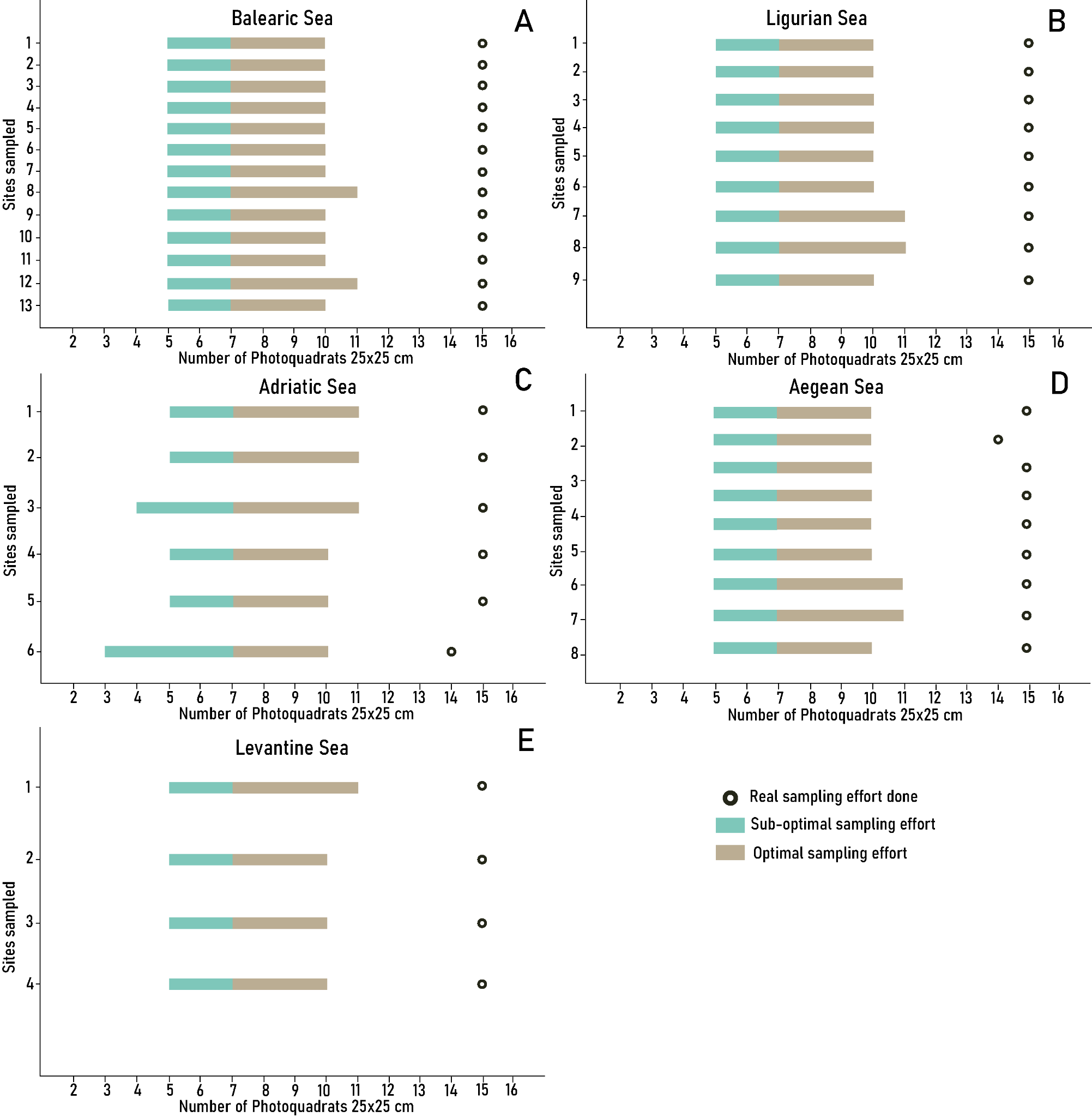

**Figure S10.** Sampling effort at each site compared with effort classified by SSP (Guerra-Castro et al., 2021) for 50 x 50 cm visual quadrats in the shallow-depth zone across three regions. Each panel is a region and each row a site. Bars show the number of transects classified as sub-optimal (gain in precision per additional transect of 10–5 percentage points of the multivariate pseudo standard error, MultSE, at two transects) and optimal (5–2.5 points) at each site, and real effort carried out (black circles).

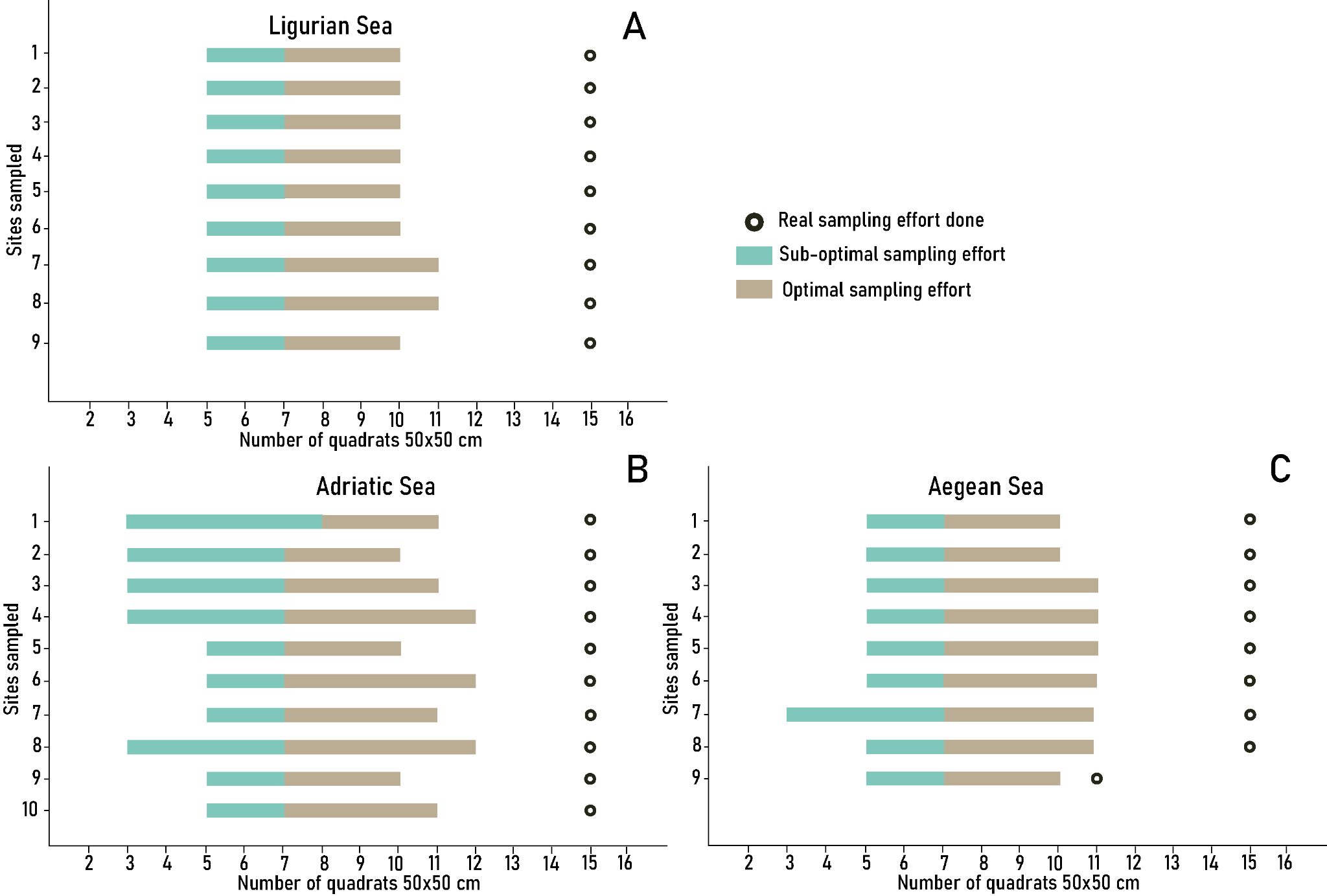

**Figure S11.** Sampling effort at each site compared with effort classified by SSP (Guerra-Castro et al., 2021) for 50 x 50 cm visual quadrats in the deep-depth zone across three regions. Each panel is a region and each row a site. Bars show the number of transects classified as sub-optimal (gain in precision per additional transect of 10–5 percentage points of the multivariate pseudo standard error, MultSE, at two transects) and optimal (5–2.5 points) at each site, and real effort carried out (black circles).

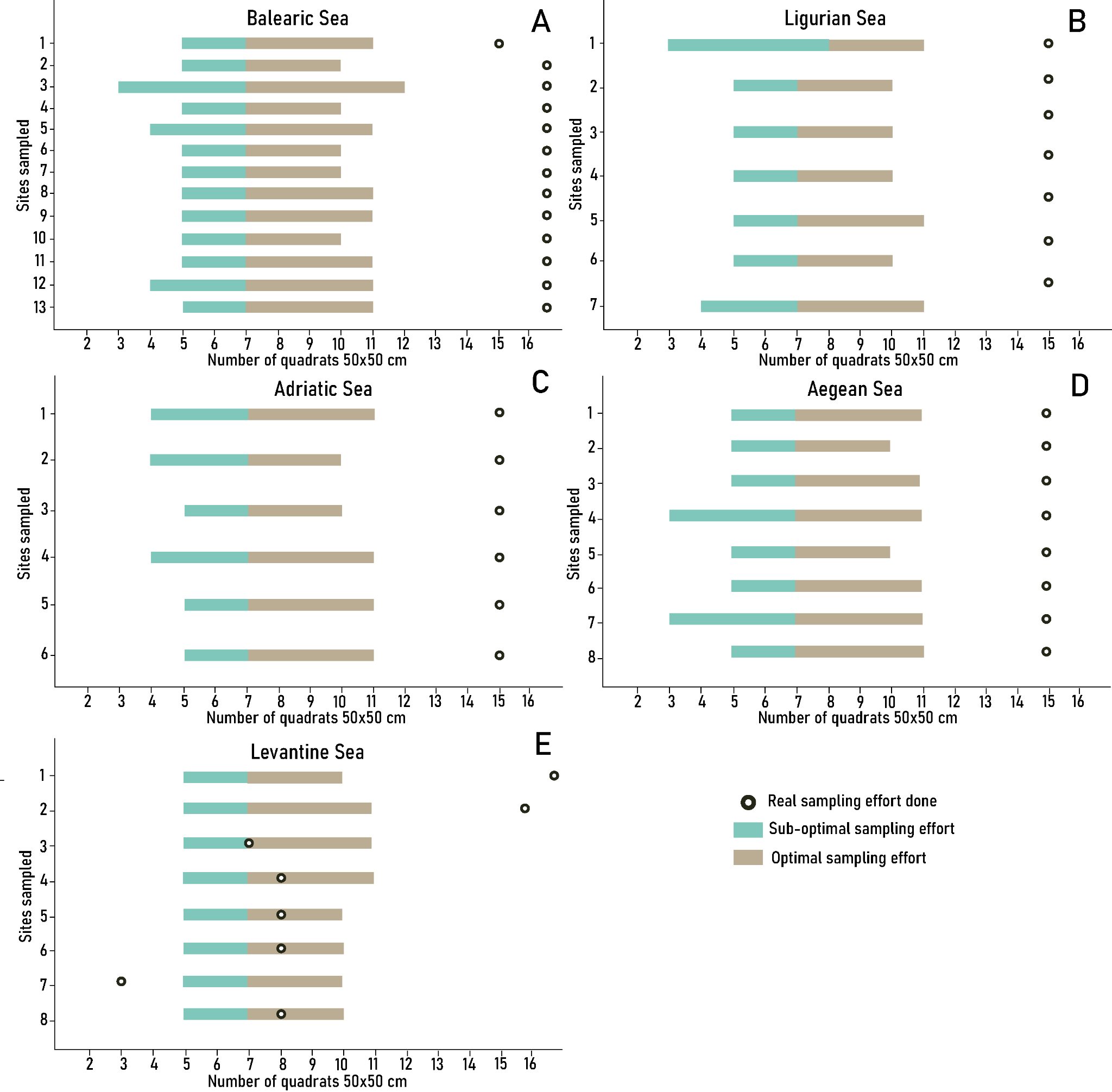

**List of documents included in the analysis:**

50. Medrano, A.C. (2020). *Macroalgal Forests Ecology, Long-Term Monitoring, and Conservation in a Mediterranean Marine Protected Area* [PhD thesis]. Universitat de Barcelona.
